# Design of biomolecular condensates to partition enzymes and metabolites for acetoin bioproduction

**DOI:** 10.64898/2026.12.24.776658

**Authors:** Virginia Jiang, Archontoula Giannakopoulou, Ka-Hei Siu, Mackenzie T. Walls, Hansen Tjo, Jing Xia, Claire DeGuzman, Jerelle A. Joseph, José L. Avalos

## Abstract

Living cells use organelles to organize metabolic reactions in space. Membraneless organelles (biomolecular condensates that enhance reaction rates of native pathways such as the purinosome for purine synthesis) have inspired metabolic engineers to control reaction dynamics of biosynthetic pathways in synthetic membraneless organelles. However, efforts so far have primarily focused on recruiting metabolic enzymes rather than substrates or intermediate metabolites. In this work, using the acetoin pathway in a cell-free system as proof of concept, we establish a framework for designing membraneless organelles capable of recruiting not only metabolic enzymes but also their small-molecule substrates, guided by an ML-driven bioinformatics algorithm and validated through molecular dynamics simulations and experiments. We show that locally increased concentrations of enzyme and substrate elevate enzymatic activity within condensates, compared to homogeneous reactions. These synthetic membraneless organelles that recruit enzymes, substrates, and intermediate metabolites can enhance biosynthetic pathway activity for chemical production.

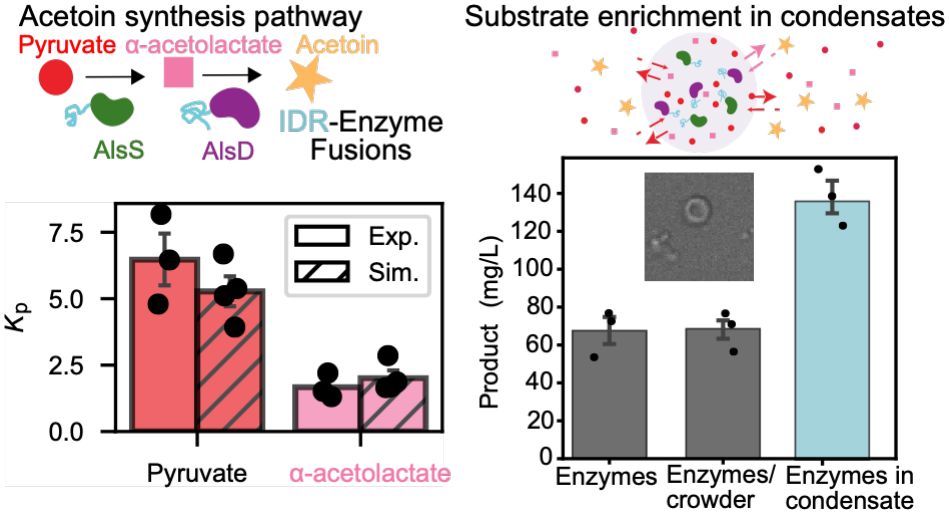

## Introduction

Enzymatic synthesis of key compounds has the potential to increase resource-efficiency of processes in the pharmaceutical, food, specialty, and fine chemical industries.^1^ However, a key limitation of biosynthetic approaches for industrial chemical production, is the diversion of substrates or pathway intermediates into competing side reactions, whether in living cells or cell-free systems. This metabolic branching reduces flux toward the desired product, ultimately lowering production rates, final titers, and overall yields^2,3^. Therefore, to fully realize the potential of metabolic engineering, we need strategies to control the spatial distribution of enzymes and metabolites to direct flux towards a product of interest.

In nature, to reduce loss of flux, cells spatially organize enzymatic reactions central to cellular metabolism in organelles. Though many pathways are compartmentalized in membrane-bound organelles, such as mitochondria, peroxisome, and others,^4^ membraneless organelles (often referred to as biomolecular condensates) have also been found to be ubiquitous means of organizing reactions^5–7^. Membraneless organelles can act as compartmentalized microreactors for native multi-enzyme, multi-metabolite pathways, such as the purinosome, nucleolus, and G-body, which respectively coordinate purine biosynthesis, ribosome biogenesis, and glycolysis^9–11^. Unlike membrane-bound organelles, membraneless organelles possess rapid molecular exchange and so present a unique opportunity for controlling reaction dynamics of synthetic pathways for engineering purposes^12^. Additionally, because they lack enclosing biological membranes, they impose minimal barriers to the transport and exchange of small molecules, including metabolites and cofactors.

However, mimicking this level of organization in engineered systems is challenging. Efforts so far have predominantly focused on applying biomolecular condensates as scaffolds for recruiting enzymes. In certain cases, using non-biological nanoparticle scaffolds to colocalize sequential enzymes has been suggested to promote substrate channeling, stabilize active site conformers, and increase effective enzyme concentrations^13,14^. In biomolecular condensates, certain enzymes have been shown to exhibit enhanced turnover and altered kinetic parameters^15,16^ and several examples exist of industrially relevant biocatalysis in biomolecular condensates^17–19^. But condensates are distinct from inert scaffolds: condensates possess solvent properties such as polarity, pH, and viscosity^20–23^ that may affect rates of reaction in addition to increasing the local concentration of recruited enzymes.

Many of these physicochemical solvent properties arise from sequence-specific interactions formed by intrinsically disordered regions (IDRs) that drive condensate formation via processes such as phase separation^5,8^. Here, we probe one such property: the partitioning of small-molecule substrates, to design membraneless organelles that enhance enzymatic flux towards a desired pathway. As proof-of-concept, we apply these designer microreactors to accelerate the production of acetoin (3-hydroxy-2-butanone), a chemical commonly used in the food, fragrance, and polymer industries. Biosynthesis of acetoin^24^ holds the potential to displace conventional means of production that at present relies upon fossil fuel feedstocks^25^. However, to make biosynthesis of acetoin more economically competitive with chemical synthesis we need strategies for increasing reaction rates and titers. Here, we propose that this can be achieved through colocalization of enzymes, the substrate pyruvate, and the intermediate α-acetolactate in biomolecular condensates.

In this work, we developed membraneless organelles capable of not only co-localizing enzymes of the acetoin pathway, but also their small-molecule substrates and intermediates (i.e., pyruvate and α-acetolactate) to enhance acetoin production. We achieved this using a deep learning method^26^ to identify IDRs with motifs that induce partitioning of pyruvate and α-acetolactate and fusing the IDRs to enzymes in the acetoin synthesis pathway. We found that co-condensation enhances enzyme-specific activities and final acetoin production compared with dispersed enzymes and inert crowder controls, whereas IDR-enzyme fusions alone, in the absence of phase separation, yielded no effect on enzymatic activity performance. These results indicate that the observed increases in enzyme activity arise from selective partitioning of the substrate and mesoscale organization rather than generic crowding alone. Furthermore, coarse-grained molecular dynamics (MD) simulations and experiments validate the preferential enrichment of pyruvate and α-acetolactate within the condensate. Lastly, we demonstrate that creation of a pyruvate pool within a biomolecular condensate can shift flux towards a desired pathway branch when the desired enzymes are recruited. Our work thus establishes that targeted partitioning of small-molecule metabolites can be used in tandem with enzyme recruitment to redirect metabolic flux in synthetic membraneless organelles.

## Results

### Designing phase-separating IDR-enzyme fusions

Our aim was to create IDR-enzyme fusions, where the IDRs drive condensate formation and the condensate environment can selectively recruit small-molecule substrates and intermediations for the bioproduction of acetoin. We hypothesized that IDRs can selectively recruit small molecules and reaction intermediates through sequence-encoded interactions. Therefore, we searched for IDRs that would partition pyruvate and α-acetolactate, the key precursors in acetoin biosynthesis (Figure 1a). As both metabolites are weak organic acids (i.e., negatively charged near pH 7), we hypothesized that fusing IDRs with a high fraction of basic residues would form condensates enriched in these small-molecule substrates and increase the rate of catalysis through mass action. To enable high-throughput identification of potential candidate IDRs, we employed a deep-learning approach based on IDR bioinformatics^26,27^. As ATP is also a negatively charged small-molecule substrate that has been previously shown to be colocalized in condensates with native ATPases^28^, we hypothesized that the IDRs in ATPases should have sequence features that promote interactions with negatively charged small molecules. Therefore, we searched amongst ATP-dependent DEAD-box RNA helicases for those containing disordered low-complexity domains (LCDs) with some likelihood to partition small organic acids (see Methods). Accordingly, we identified the N-terminal LCD of Laf1 (residues 1-168) from *Caenorhabditis elegans* (referred to here as Laf1n) as a sequence that undergoes liquid-liquid phase separation under native conditions (20°C, below 500 mM NaCl, above 1 µM Laf1n concentration) ^22,29^ that would also likely partition pyruvate and acetolactate in its condensates (Supplementary Fig. 1). Additionally, Laf1n has been previously shown to partition negatively charged metabolites^30^

**Figure 1:**
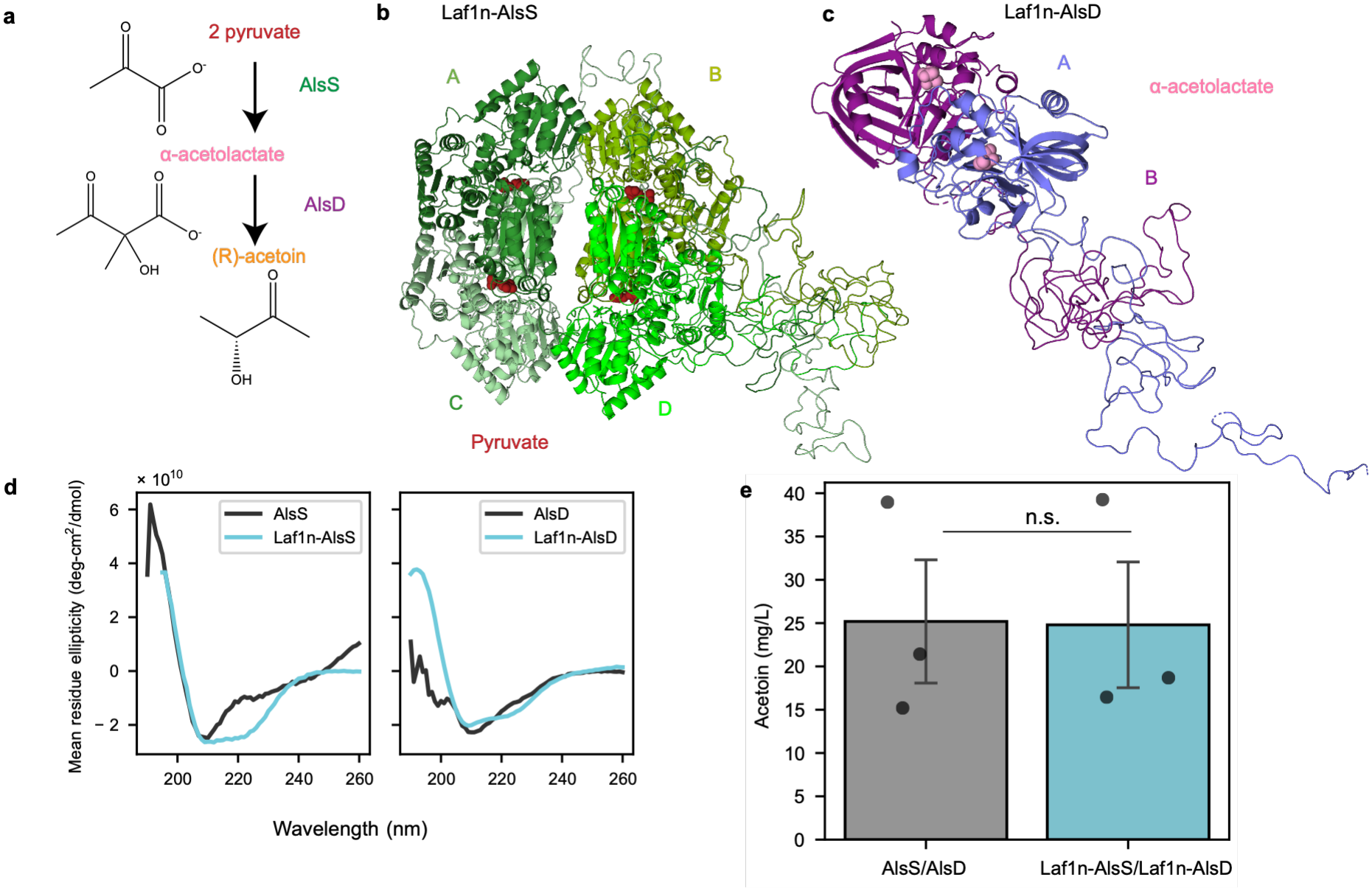
Fusion of Laf1n does not affect individual enzyme structure or activity. (a) Two-step cascade reaction for conversion of pyruvate to acetoin using the enzymes AlsS and AlsD. (b) Consensus poses from multiscale modeling of folded and intrinsically disordered domains of Laf1n–AlsS and (c) Laf1n–AlsD. Proteins are represented as cartoons with each chain colored separately and small molecules are represented as spheres. (d) CD spectra of AlsS/Laf1n–AlsS and AlsD/Laf1n–AlsD. (e) Acetoin titers produced by the free AlsS/AlsD enzyme cascade and Laf1n fusion constructs, under supercritical conditions (2 M NaCl, 37°C). Error bars represent standard error of the mean; n.s. corresponds to p>0.05, data is taken from three independent replicates.

Based on these results, we designed fusion constructs in which Laf1n acts as a scaffold to drive biomolecular condensate formation and recruit enzymatic cargo. Specifically, we fused Laf1n to the N-termini of two enzymes in the acetoin biosynthetic cascade, acetolactate synthase (AlsS) and acetolactate decarboxylase (AlsD) from *Bacillus subtilis* (Fig. 1a). Our goal was to test whether IDR-driven condensate formation, together with sequence-dependent metabolite partitioning, could enhance the effective reaction rate of a multistep enzymatic pathway.

To deconvolute the effects of condensate formation and direct fusion of Laf1n on enzymatic properties, we first investigated whether fusing the IDR would perturb the structural integrity of the catalytic sites of the fusion protein. We developed a multiscale modeling approach to assess the conformational landscape of multidomain, partially disordered proteins at two resolutions. At the atomistic resolution, we used Monte Carlo-based ligand docking through Rosetta^31,32^ to determine the structures of the enzymes bound to their respective substrates. At the residue-resolution, we leveraged MD simulations using the Mpipi forcefield^33^ to capture the transient conformations visited by the IDR-enzyme fusion constructs^33^. We modeled fusions of Laf1n to the N-termini of each monomer in the catalytically active multimers of AlsS (tetramer) and AlsD (dimer). In coarse-grained simulation, after equilibration (Supplementary Fig. 2a-b), no sustained contacts between Laf1n and the active sites on each enzyme were observed (Supplementary Fig. 3a); with most observed contacts occurring between Laf1n residues (Supplementary Fig 3b). Similarly, in the simulation-derived consensus poses of the fusion enzymes, no contacts occur between the active site and IDRs (Fig. 1b, c).

With structural models of the fusion constructs in hand, we next expressed in *E. coli* and purified the N-terminal Laf1n–enzyme fusions as well as AlsS and AlsD without the Laf1n fusion and verified their apparent molecular weight and purity by SDS-PAGE (Supplementary Fig. 4). To assess whether IDR fusions perturb the enzyme structures, we performed circular dichroism (CD) spectroscopy on both the free enzyme and their Laf1n-fused counterparts. Results showed that the characteristic minima at 208 nm and 220 nm remained unchanged upon fusion, indicating that the α-helical content of the enzymes is preserved (Fig. 1d). These results suggest that addition of the Laf1n IDR does not measurably alter the secondary structure of either enzyme. Thus, at the level of individual proteins, Laf1n fusion in isolation is not expected to impair catalytic function or acetoin production through large-scale structural disruption of the enzymes.

To determine the effect of Laf1n fusions on enzyme activity in the absence of condensate formation, we evaluated enzyme activity under homogeneous, single-phase conditions. We first identified supercritical solution conditions, 2 M NaCl and 37°C, under which no Laf1n condensates were observed (Supplementary Fig. 5). Under these conditions, we measured acetoin production from the Laf1n–AlsS and Laf1n–AlsD fusion cascade and compared it to that of the unfused AlsS and AlsD enzymes in the same buffer (Fig. 1e). We found no significant difference in acetoin titers between the fused and free enzyme systems (t-test, p=0.97). These results indicate that, in the one-phase regime, fusion to the Laf1n IDR does not measurably alter the catalytic activity of either AlsS or AlsD.

### Assessing phase separation propensity of Laf1n–enzyme fusions

The Laf1n IDR has previously been established as a robust driver of phase separation^22^. Consistent with this behavior, we observed via microscopy that Laf1n–AlsS and Laf1n–AlsD fusion proteins form condensates at low salt (20 mM) and reduced temperature (25°C) (Fig. 2a), consistent with upper critical solution temperature phase behavior^29^. To further characterize the phase behavior of our designed fusions, we constructed phase diagrams *in silico* for a mixture of Laf1n–AlsS to Laf1n–AlsD in the temperature–density plane using residue-resolution MD simulation at both physiological (150 mM NaCl) and high-salt (1.5 M NaCl) conditions (Fig. 2b). A 4:1 molar ratio of AlsS to AlsD fusions was chosen from a previously reported reaction optimization^34^. A representative simulation frame (Fig. 2c) of a nucleated Laf1n scaffold condensate at 25°C and 150 mM NaCl illustrates the formation of droplets, analogous to those observed in microscopy (Fig. 2d). In contrast, no droplets were observed for the unfused AlsS and AlsD enzymes, either in simulations or by confocal microscopy (Supplementary Fig. 6). Together, these results demonstrate that Laf1n functions as a scaffold that drives condensate formation, while AlsS and AlsD act as compatible recruited enzymatic cargo within these synthetic biomolecular condensates.

**Figure 2:**
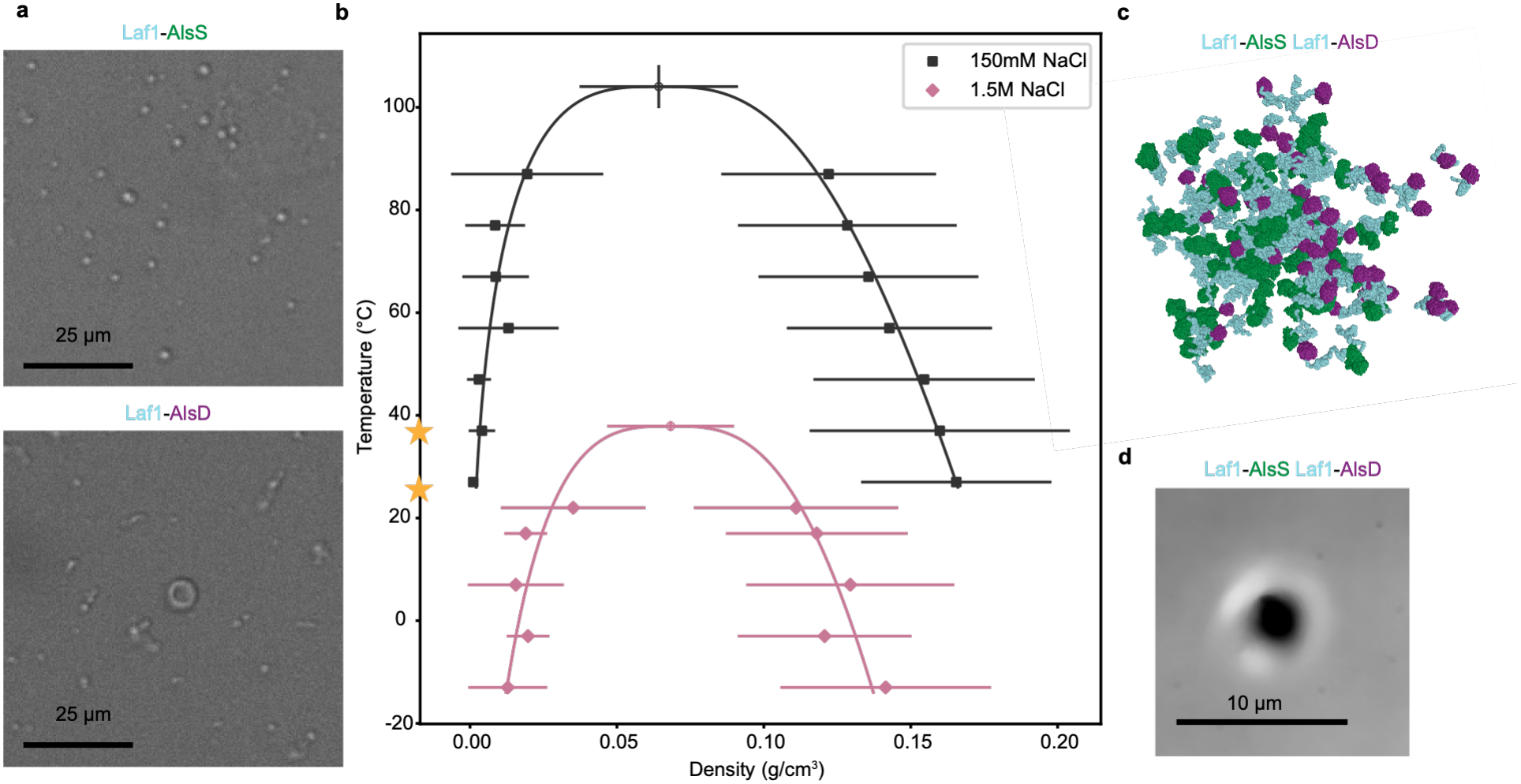
Laf1–AlsS and Laf1–AlsD coalesce into droplets. (a) Confocal microscopy images of droplets formed by (top) Laf1n–AlsS and (bottom) Laf1n–AlsD fusion proteins. Imaging was performed at 25°C in the presence of 20mM NaCl and 5% v/v PEG. (b) *In silico* phase diagrams in the temperature-density plane at two different salt concentrations, computed via direct-coexistence slab simulation of a 4:1 molar ratio mixture of Laf1-AlsS and Laf1-AlsD. Error bars represent the standard deviation measured by averaging across time-independent blocks. Measured values are represented in solid diamonds or squares, while fitted critical temperatures are represented as open circles. Temperatures where experiments were performed are denoted with a star. (c) Representative snapshot of a droplet formed in nucleation simulation from a mixture of Laf1–AlsS and Laf1–AlsD, with 108 chains of Laf1n–AlsS and 54 chains of Laf1n–AlsD. (d) Laf1n–AlsS and Laf1n–AlsD form droplets in widefield microscopy. Imaging was performed at 25°C, 20 mM NaCl, 5% v/v PEG.

### Laf1n condensates elevate enzyme specific activity and acetoin production

We then characterized the enzyme activity of the Laf1n fusion constructs in the phase-separated state. For AlsS, we monitored the conversion of pyruvate to α-acetolactate, by measuring the acetoin produced by acid hydrolysis of acetolactate (see Methods). In parallel, AlsD activity was determined by measuring the conversion of α-acetolactate to acetoin. In both cases, measurements were performed for the free enzymes and their corresponding Laf1n fusions. Fusion to Laf1n led to a substantial enhancement in enzymatic performance under condensate-forming salt and temperature conditions. For AlsS, the specific activity within Laf1 condensates increased over 500-fold compared to the non-fused enzyme. Similarly, AlsD exhibited an approximately fivefold increase in specific activity upon partitioning into Laf1n droplets (Fig. 3b). These results demonstrate that phase separation driven by Laf1n significantly boosts enzyme activity.

**Figure 3:**
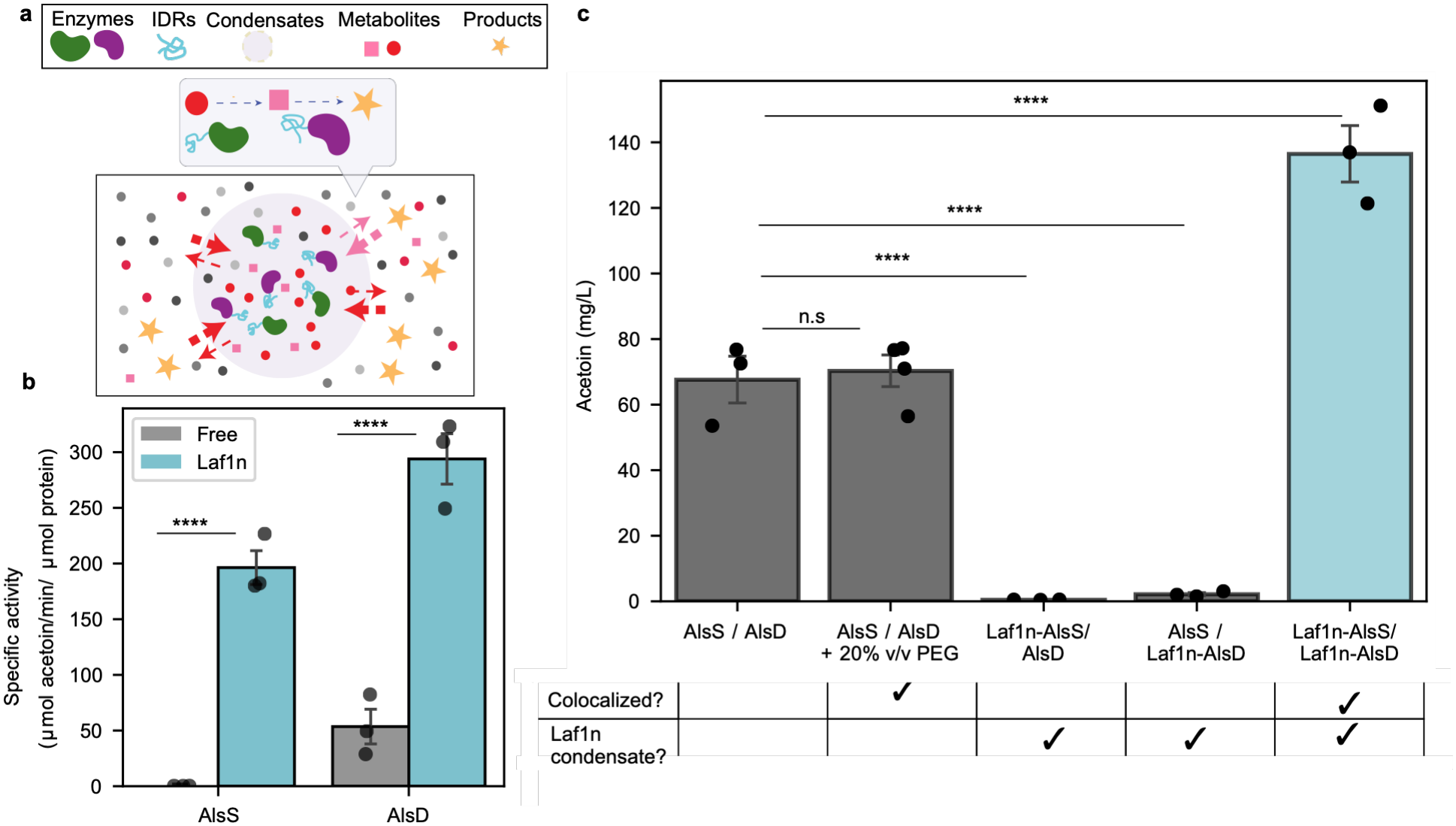
Condensate formation, driven by Laf1n fusion constructs, boosts enzyme activity. (a) Schematic showing an enzymatic cascade reaction within a phase-separated droplet, formed via multivalent interactions between IDRs. Enzymes are recruited to the dense phase through covalent fusion to IDRs. The dense phase selectively partitions substrates and intermediates based on the physicochemical properties of the IDR sequence. (b) Specific activity of each enzyme is enhanced upon Laf1n fusion and droplet formation. (c) Acetoin titers increase only when the pathway enzymes are colocalized through the Laf1n IDR. Error bars represent standard error of the mean; data is taken from three independent replicates, n.s. corresponds to p>0.05, **** corresponds to p<0.001.

To further characterize enzyme behavior under phase-separated conditions, we quantified acetoin production across a range of substrate concentrations for each enzyme, with and without Laf1n fusion, and compared apparent Michaelis-Menten parameters (Supplementary Fig. 7). Unlike what we observed in the one-phase regime above, Laf1n fusion led to a decrease in apparent *K*_M_ values (Table 1), indicating a modest increase in apparent substrate affinity for Laf1n–AlsD (t-test, p=0.41 for AlsS/Laf1n–AlsS, p=0.04 for AlsD/Laf1n–AlsD). In addition, the apparent turnover number increased for both enzymes upon Laf1n fusion (Table 1, Fig. S6a-d) (t-test, p=0.05 for AlsS/Laf1n–AlsS, p=0.01 for AlsD/Laf1n–AlsD). Together, these changes resulted in a significant increase in catalytic efficiency (*k*_cat_ /*K*_M),_ for both AlsS and AlsD when each enzyme was separately localized within condensates.

**Table 1:**

| **Enzyme** | **Apparent *K*<sub>M</sub> (mM)** | **Apparent *k*<sub>cat</sub> (s<sup>-1</sup>)** | ***k*<sub>cat</sub> /*K*<sub>M</sub> (1/(M-s))** |
|---|---|---|---|
| AlsS | 2.42 ± 1.14 | 0.67 ± 0.10 | 277.35 ± 137.62 |
| Laf1n–AlsS | 1.37 ± 0.67 | 3.61 ± 0.69 | 2636.30 ± 1385.91 |
| AlsD | 1.59 ± 0.12 | 1.41 ± 0.10 | 886.76 ± 89.71 |
| Laf1n–AlsD | 0.35 ± 0.01 | 4.56 ± 0.11 | 13195.43 ± 531.91 |

These effects on enzyme specific activity translate to elevated cascade activity in biomolecular condensates. However, mechanisms for this observed increase are unclear: the local environment within Laf1n condensates varies substantially from that of the homogeneous, free enzyme solution. Enzyme concentrations are elevated within droplets, potentially introducing macromolecular crowding effects; cascade enzymes are spatially colocalized, which may contribute to cluster-mediated substrate channeling^35^; and the physicochemical properties of the Laf1n IDR may further influence the availability and partitioning of small molecule substrates and intermediates (Fig. 3a). To disentangle the contributions of these factors to the observed enhancement in specific activity, we systematically compared acetoin production across different conditions (Fig. 3c). Specifically, we evaluated (i) the free enzyme cascade, (ii) free enzymes subjected to macromolecular crowding via 20% (v/v) of the entropic crowder PEG-8000 to induce colocalization without the Laf1n IDR, (iii) systems in which only a single enzyme in the cascade is recruited to Laf1n condensates, and (iv) systems where both enzymes are recruited to Laf1n condensates.

We observed no significant difference in acetoin production between the PEG-induced crowded condition and the free enzyme control, indicating that proximity due to macromolecular crowding alone does not account for the enhanced activity. In contrast, selective recruitment of a single enzyme (either AlsS or AlsD) to Laf1n condensates resulted in a marked decrease in acetoin production relative to the homogeneous system, suggesting that partial compartmentalization disrupts pathway flux. However, co-recruitment of both AlsS and AlsD into Laf1n condensates led to a significant (p < 0.001) ∼2-fold increase in total acetoin production compared to the non-recruited control. Together, these findings demonstrate that the enhancement in acetoin production arises from the coordinated clustering of cascade enzymes within Laf1n condensates and the unique condensate microenvironment, rather than from a nonspecific macromolecular crowding effect.

### Pyruvate and α-acetolactate are enriched in Laf1n–AlsS and Laf1n–AlsD condensates

We hypothesized that Laf1n could be recruiting pyruvate and α-acetolactate, so to obtain molecular-level insights into the properties of Laf1n condensates that increase enzyme specific activity, we turned to molecular simulation. We extended the existing Mpipi force field to include parameters for small-molecule metabolites like pyruvate and α-acetolactate by similarly fitting the interaction potentials with terms derived from all-atom potential of mean force calculations (Fig. 4a; see Methods). We then applied these parameters to coarse-grain pyruvate and α-acetolactate into single beads compatible with our one-bead-per-amino acid protein model (Fig. 4a).

**Figure 4:**
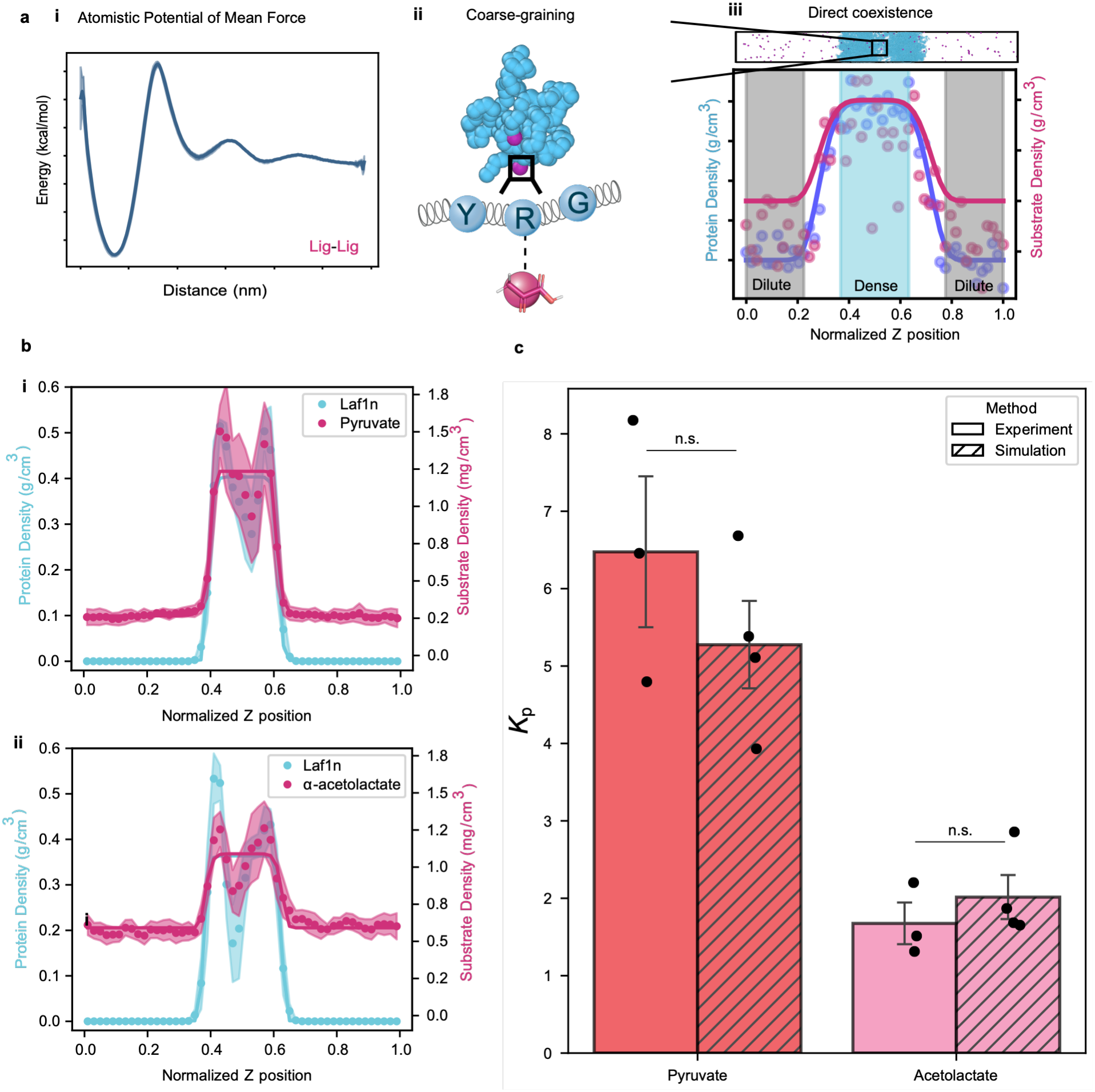
Laf1n–enzyme condensates preferentially partition pyruvate and α-acetolactate. (a) The computational workflow applied here to characterize small molecule partitioning into biomolecular condensates involves using (i) potential of mean force measurements calculated via atomistic simulation to inform (ii) one-bead-per-molecule coarse-grained model parameters. These parameters enable large-scale, long-timescale (iii) direct-coexistence slab simulations of the dense and dilute phase, from which partition coefficients can be measured. (b) Density profiles of direct coexistence slab simulation, calculated for Laf1n and (i) pyruvate or (ii) α-acetolactate. (c) Calculated experimental and simulated partition coefficients. Error bars represent standard error of the mean; n.s. corresponds to p>0.05, data is taken from three independent replicates.

We performed simulations of a single Laf1n chain with a molar excess of metabolite to protein to saturate all possible interaction sites for accelerated sampling in all-atom and coarse-grained simulation and computed protein–small molecule contact frequencies. Total contact frequencies between Laf1n and pyruvate or α-acetolactate did not significantly vary between all-atom and coarse-grained simulation, lending support to our parameterization scheme (Supplementary Fig. 8a, b). Next, to probe which Laf1n sequence features coordinate pyruvate or α-acetolactate binding, we took two orthogonal approaches: applying bioinformatics tools and through examining the spatial profile of Laf1n–metabolite binding from single-chain simulation. As previously described, we have annotated sequence motifs with greater prevalence in ATP-dependent RNA helicases than in the overall human proteome and found high occurrence of positively charged motifs^26^. We hypothesized that these positively charged regions could be implicated in binding pyruvate and α-acetolactate, increasing recruitment of these negatively charged metabolites to the condensate. The Laf1n IDR contains poly-A, poly-N, and RGG-like regions, spaced such that the RGG motifs occur in a diblock pattern (Supplementary Fig. 9a, b). To develop a spatial profile of small molecule binding along the Laf1n IDR, we calculated per-residue contact frequency in all-atom and residue-resolution simulations and overlaid the identified sequence motifs (Supplementary Fig. 9a, b). For pyruvate and α-acetolactate, in both simulated resolutions most of the contacts fall in the two RGG-like motif regions in Laf1n (Supplementary Fig. 9c).

The contact profiles suggest that there exist some favorable interactions between Laf1n and pyruvate or α-acetolactate, which may contribute to elevating the local concentration of pyruvate and α-acetolactate within Laf1n condensates relative to the dilute phase. To directly measure small molecule partitioning in simulation, we ran direct coexistence slab simulations (Fig. 4aiii) to obtain time-averaged density profiles of the protein and small molecule. Using these simulations, we determined the bounds of the protein dense and dilute phase to calculate metabolite partition coefficients. Both pyruvate and α-acetolactate were enriched in the dense phase, by 600% for pyruvate and by 200% for α-acetolactate relative to the dilute phase (Fig. 4b).

We corroborated this elevation in the local concentration of pyruvate and α-acetolactate by experimentally measuring concentrations of each metabolite in the dense and dilute phases of mechanically separated condensates composed of the Laf1n IDR. Consistent with our simulation results, concentrations of pyruvate and α-acetolactate were elevated in the Laf1n dense phase, and measured partition coefficients did not significantly differ from those obtained from simulation (Fig. 4c). Overall, these results validate our physics-based model and suggest that the environment of Laf1n condensates may increase specific activity of AlsS and AlsD due to mass action effects by elevating local pyruvate concentration.

Next, we examined if condensates formed of AlsS and AlsD (in the absence of the Laf1n IDR) partition pyruvate. Earlier, we observed that colocalization of AlsS and AlsD through addition of PEG-8000, an entropic crowder, did not result in a significant increase in acetoin titer (Fig. 3c). We induced phase separation in simulation through an analogous process by adding 20% v/v PEG-8000 to AlsS and AlsD yielding a PEG-rich phase and an enzyme-rich phase. In these simulations, when pyruvate or α-acetolactate was introduced and equilibrated, we observed no preferential enrichment of small-molecule metabolite in the enzyme-rich phase relative to the PEG-rich phase (Supplementary Fig. 10a, b). The predicted lack of small-molecule enrichment may help explain why crowder-induced phase separation alone did not improve experimentally observed acetoin production.

We then applied the computational model to understand if Laf1n condensates could also increase production of acetoin by facilitating α-acetolactate cluster channeling. We hypothesized that pyruvate and α-acetolactate diffusion would be reduced in the dense phase due to the presence of favorable intermolecular interactions between Laf1n and metabolite. To investigate this hypothesis, we evaluated these dynamic properties in coarse-grained MD simulation using previously described methods.^36,37^ Indeed, the dynamic viscosity of pyruvate and α-acetolactate in the dense phase is 20.79 ± 0.93 and 38.91 ± 0.192 times higher than in the dilute phase. Similarly, the dilute phase diffusion constant is 719.55 ± 0.078 and 50.89 ± 0.21 times higher for pyruvate and α-acetolactate respectively than in the dense phase. As the enzymes are primarily localized in the dense phase, we hypothesized that these slowed dynamics in the dense phase would reduce diffusive losses of substrate to the dilute phase. However, reduced diffusion of the metabolites to the enzymes within the dense phase may also reduce flux to product.

### Condensates that preferentially partition substrate can redirect substrate flux to recruited enzymes

To further probe reaction/diffusion dynamics for a cascade reaction within a biomolecular condensate, we introduced a competing branchpoint for a shared substrate pool *S*_0_ that produces an unwanted by-product *P*_C_ that reduces flux to desired product *P*_B_ (Fig. 5a). We extended the steady-state continuum model framework developed by Castellana and colleagues^35^ to include imperfect enzyme partitioning and variable substrate partitioning inside and outside of the condensate.

**Figure 5:**
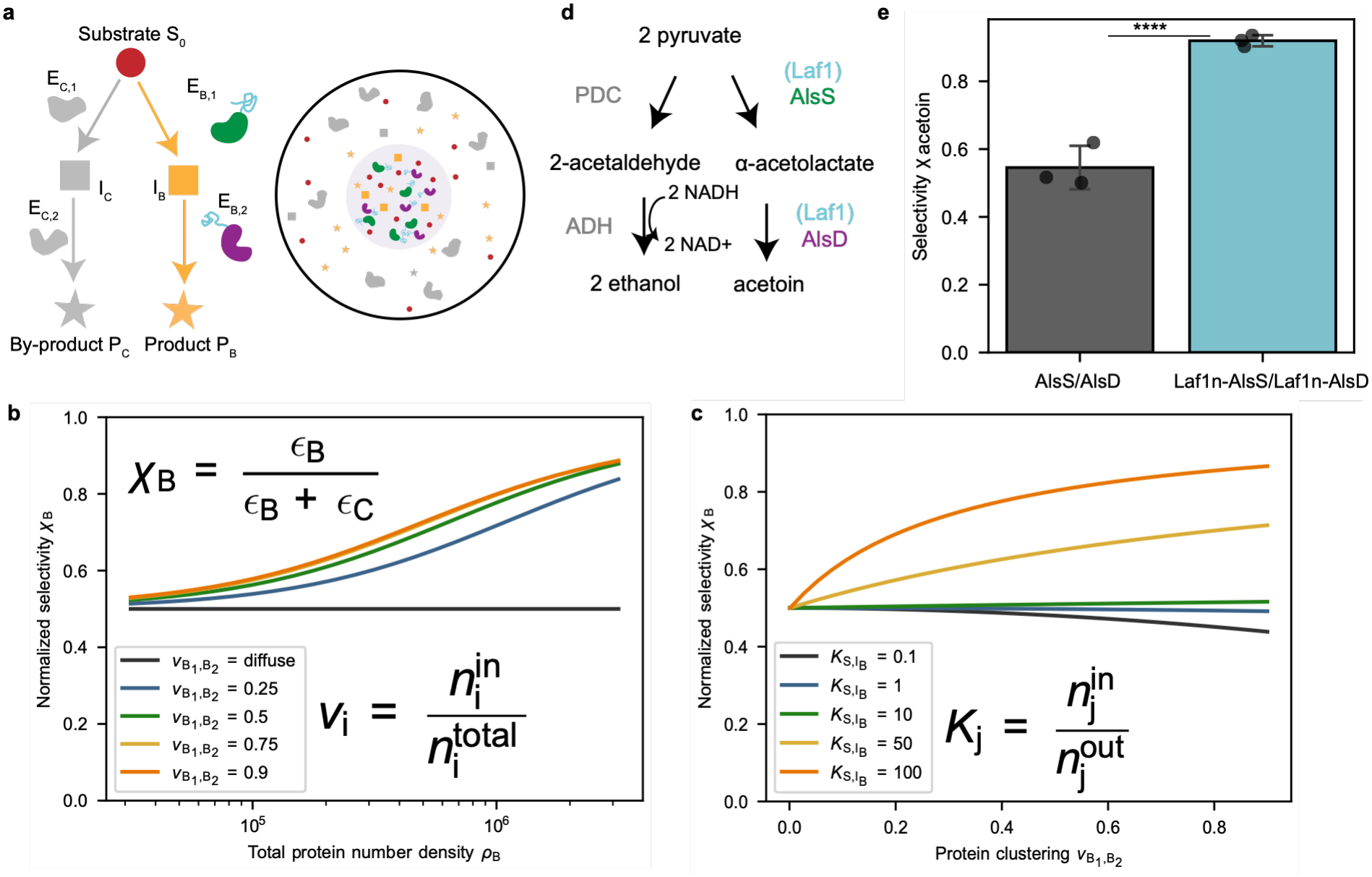
Condensates composed of IDR–enzyme fusions can redirect substrate flux away from competitor enzymes that are not partitioned. (a) Schematic diagram of enzymatic pathways competing for shared substrate pool. The shared substrate pool is denoted by *S*_0_ which can be converted to product by either a desired pathway B (enzymes *E*_B,1_ and *E*_B,2_) or a competitor pathway C (enzymes (*E*_C,1_ and *E*_C,2_), via the corresponding intermediates (*I*_C_ and *I*_B_). (b) Continuum reaction**–**diffusion model finds that high enzyme recruitment *ν*_i_ (defined as the number of a given species of enzyme inside the cluster *n*_i_ ^in^, divided by total number of enzymes of that species *n*_i_ ^total^) is necessary for high selectivity for desired product *χ*_B_. Selectivity *χ*_B_ is defined as the substrate flux to desired product B, labeled as efficiency ɛ_B_, divided by the total substrate flux to either product of interest B or side product C. (c) Continuum reaction**–**diffusion model predicts that high substrate partitioning *K*_j_, defined as the ratio of small molecule metabolites (substrates or intermediates) inside the cluster to the number outside the cluster (*n*_j_ ^in^/ *n*_j_ ^out^) is necessary for high selectivity for desired product *χ*_B_. Enzymes are denoted with index i while small molecules are denoted with index j. d) Schematic diagram showing analogous experimental system to a), where we introduce a competing ethanol synthesis pathway for a shared pyruvate substrate pool. e) When desired pathway enzymes are spatially colocalized with the substrate of interest, selectivity for acetoin increases significantly over the homogenous solution case. **** corresponds to p<0.001.

The theoretical model considers two enzymatic cascades, where each enzyme’s propensity to cluster (i.e., form a condensate) can be set by *ν*_i_, which is equivalent to the fraction of a given enzyme in the cluster (*n*_i_ ^in^) over the total number of that enzyme in the system, such that the cascade producing the by-product is not recruited into the condensate while the enzymes producing the desired product are recruited (Fig. 5a). Initial metabolite concentration in and out of the condensate can also be set through partition coefficients. Overall selectivity can be assessed in terms of efficiency ɛ_j_, the flux to desired product *j* divided by the total substrate flux. Normalized selectivity for the desired product is defined by *χ*_B,_ which is the ratio of the conversion of substrate to desired product *P*_B_ to the total conversion of substrate to product (Supplemental Equations).

We applied this model to first understand how varying the recruitment of enzymes that produce the desired product affects the degree of selectivity of a given pathway, keeping all other parameters equal. When there is no spatial variation in enzyme concentration (i.e. uniformly dilute concentrations of desired pathway B enzymes *E*_B,1_, *E*_B,2_ and competitor pathway C enzymes*E*_C,1_, *E*_C,2_; pathway diagram shown in Fig. 5a) there is equal flux to desired product *P*_B_ and competitor product *P*_C_ and so *χ*_B_ = 0.5 at all total enzyme concentrations (Fig. 5b). Where substrate is not limiting, as condensates become enriched in enzymes producing the desired *P*_B_, selectivity *χ*_B_ for *P*_B_ increases. In other words, increasing the recruitment of enzymes in the pathway of interest to the condensate increases selectivity for pathway B.

We next investigated how small-molecule metabolite partitioning influences pathway selectivity as a function of enzyme recruitment to condensates. Where substrate and intermediate are homogenously distributed (*K*_S_, _IB_ = 1), increasing enzyme clustering alone does not increase selectivity relative to the homogeneous case (*χ*_B_ = 0.5) as this can introduce local substrate limitations. When the substrate and intermediate are not preferentially partitioned into the condensate (*K*_S_, _IB_ = 0.1), high enzyme clustering fractions can lead to substrate depletion within the condensate, ultimately reducing selectivity toward pathway B. Increasing the partitioning of substrate and intermediate species into the condensate can enhance overall selectivity; however, the extent of this improvement depends on the degree of complementarity between enzyme clustering and metabolite partitioning. Maximal flux toward the desired product is achieved only when the two pathway B enzymes are strongly recruited and substrate and intermediate metabolite partitioning into the condensate is high (Fig. 5c). This regime enables the formation of a localized microenvironment enriched in both catalysts and reactants, effectively insulating the pathway from competing reactions and promoting efficient flux redirection.

Building on these predictions, we hypothesized that introducing a competing pathway would diminish flux toward acetoin in a homogeneous system, but this effect could be mitigated by spatial organization within Laf1n condensates. To test this hypothesis experimentally, we introduced a competing cascade consisting of the enzymes pyruvate decarboxylase (PDC) and alcohol dehydrogenase (ADH) from *S. cerevisiae* into both the free and Laf1n-recruited acetoin-producing systems (Fig. 5d). Product distributions were quantified by measuring ethanol and acetoin concentrations, allowing calculation of acetoin selectivity (*χ*_acetoin_ = [pyruvate converted to acetoin]/[total pyruvate converted to ethanol or acetoin]). In the homogeneous (one-phase) system, no strong preference for either pathway was observed, with flux distributed nearly evenly between acetoin and ethanol production: *χ*_acetoin_ = 0.54 ± 0.06 (Fig. 5e). In contrast, when the acetoin-producing enzymes were fused to Laf1n and thus recruited into condensates while the competing PDC/ADH were not, flux was strongly biased toward acetoin formation: *χ*_acetoin_ = 0.91 ± 0.02 (Fig. 5e). These results suggest that spatial localization of substrates and enzymes can effectively drive metabolic flux toward a desired pathway, even in the presence of competing reactions, and without requiring modifications to enzyme primary sequence.

## Discussion

In recent years, synthetic condensates have emerged as a promising avenue for metabolic engineering. However, simply compartmentalizing enzymes within condensates does not necessarily increase pathway flux. Small molecule diffusion will almost always outpace turnover by downstream enzymes. To enhance metabolic activity, key substrates and metabolic intermediates must also preferentially partition into the condensate, where they can be efficiently processed by downstream enzymes before diffusing. Here, we show that the N-terminal IDR of Laf1 drives the formation of biomolecular condensates that selectively partition pyruvate and α-acetolactate. Fusion of Laf1n to the acetoin synthesis pathway enzymes AlsS and AlsD generates a compartmentalized microreactor that accelerates apparent enzymatic rates by several orders of magnitude relative to the cytosolic state and increases final acetoin titers by approximately two-fold. In the one-phase regime, Laf1n fusion does not measurably alter enzymatic activity, indicating that the observed enhancements arise specifically from phase separation rather than intrinsic changes to enzyme structure. These results support a mechanism in which IDR-mediated compartmentalization spatially organizes cascade enzymes together with their substrates and intermediates, thereby promoting efficient pathway flux. Consistent with this interpretation, introducing the competing PDC/ADH ethanol production pathway that lacks such spatial colocalization results in a substantial reduction in flux to ethanol compared to the homogeneous solution.

This work serves as a proof-of-concept for the use of engineered biomolecular condensates to spatially organize cascade enzymes together with their substrates and intermediates for the bioproduction of industrially relevant compounds. Acetoin has been named one of the top thirty value-added chemicals from biomass by the Department of Energy^25^, reflecting its broad importance in the food and flavoring industries. Currently, acetoin is predominantly produced by radical-based processes from fossil fuel-derived feedstocks, which yield racemic mixtures^38^. For some applications, this lack of stereochemical control necessitates additional downstream processing to obtain enantiomerically pure products such as α-hydroxyketone derivatives, liquid crystals, and pharmaceuticals^38^. Leveraging the improved pathway selectivity enabled by biochemical production thus strengthens the viability of biocatalytic acetoin production compared to existing means.

The kinetic parameters determined in this study for *B. subtilis* AlsS and AlsD show significant improvement (on the order of magnitude) in apparent catalytic efficiency (*k*_cat_/*K*_M_) as compared to the homogeneous case (Table 1). The turnover number is a function of enzyme concentration, while the Michaelis constant estimates the substrate concentration at which half the maximal turnover rate is achieved. In the phase-separated system, both enzyme and substrate concentrations are spatially heterogeneous; consequently, the kinetic values reported here represent apparent, system-level averages that do not explicitly capture local concentration gradients within the condensate. In this context, we believe that mass action effects arising from the local enrichment of both enzymes and substrates within the dense phase, are a primary driver of the observed changes in apparent kinetic parameters. Notably, the catalytic efficiency (*k*_cat_/*K*_M_) for Laf1n–AlsS greatly exceeds any previously reported literature values for both wild-type and engineered variants from *B. subtilis* measured under comparable temperature conditions^39^. Although no directly comparable literature values are available for *B. subtilis* AlsD at 37°C, the Laf1n–AlsD construct similarly demonstrates a pronounced increase in catalytic efficiency relative to reported measurements at 30°C^40^, and greatly exceeds our measurements at 37°C. Together, these findings highlight how condensate-mediated concentration effects can elevate apparent enzymatic performance beyond conventional limits observed in well-mixed systems.

Partition coefficients (both calculated through simulation and measured experimentally) correlated with apparent enzymatic activity but the magnitude of the fold change in activity did not vary linearly with substrate concentration. We observed only a minimal change in apparent *K*_M_ between the free enzyme and Laf1n fusion for AlsS, indicating that the Laf1n scaffold does not introduce a pre-organization effect that enhances pyruvate binding. In contrast, consistent with modifications in the Michaelis parameters for the SUMOylation cascade upon colocalization reported by Peeples & Rosen^15^, a statistically significant decrease in *K*_M_ was observed for Laf1n–AlsD fusion relative to the free enzyme, suggesting that beyond mass action effects, improved molecular organization within the condensate may also enhance AlsD substrate affinity. In addition to these effects, the unique physicochemical environment of the condensate may further modulate enzyme structure and activity. For example, changes in the pH^23^ or hydrophobicity^41^ in the condensate relative to the homogenous case could contribute to the observed changes in enzymatic behavior.

Although we observed a significant increase in apparent catalytic efficiency, specific activity, and acetoin production in this system, such enhancements are unlikely to generalize across all enzyme cascades. Prior studies indicate that there is an optimal condensate reaction volume that maximizes cascade efficiency: condensates must be sufficiently large to enable effective intermediate channeling between enzymes, yet not so large that substrate diffusion into the dense phase becomes rate-limiting^35,42^. Consistent with this framework, confocal microscopy revealed that the Laf1n–enzyme fusion condensates described here maintain a relatively stable micron-scale droplet radius, consistent over time and in agreement with previously reported sizes for Laf1n condensates.^22^ Droplet size is governed by interfacial tension, which is itself dictated by the sequence properties of the IDR. Thus, identifying and engineering IDR sequences to tune interfacial tension, and consequently condensate reactor size, could be a promising strategy to modulate reaction rates and optimize catalytic performance. It has been previously established that colocalization within a biomolecular condensate is only beneficial to reaction rates under specific kinetic regimes^15^: namely, when the *K*_M_ of a downstream enzyme is relatively high such that the elevated substrate concentration in the condensate will increase binding to the enzyme; and when *k*_cat_ of the downstream enzyme(s) is high relative to substrate diffusion or competing reactions.^43^ The magnitude of specific activity enhancement upon Laf1n-mediated droplet formation varies markedly between AlsS and AlsD; Laf1n–AlsD exhibits an about 5-fold higher specific activity than the free AlsD, while Laf1n–AlsS shows a substantially larger improvement of 500-fold compared to its free counterpart. Notably, free AlsS is characterized by a lower apparent *k*_cat_ and a higher apparent *K*_M_ than free AlsD, placing it in a less favorable kinetic regime under homogeneous conditions. These observations suggest that enzymes starting with less efficient kinetic parameters in homogeneous conditions may derive greater benefit from recruitment to biomolecular condensates. Additional insights are needed to decouple the effects of condensate formation on apparent affinity and turnover number in order to determine if the kinetic parameters for the free enzyme case may be indicative of whether enzymes are in the correct kinetic regime to benefit from recruitment to the condensate.

Additionally, substrate diffusion within the condensate could also be a limiting factor: increased macromolecular crowding in the dense phase could hinder the formation of enzyme–substrate encounter complexes. While reduced diffusion in the dense phase has previously been shown to limit reaction rates for macromolecular processes, such as phosphorylation^44^, analogous constraints have not yet been clearly demonstrated for small molecule substrates, which typically exhibit faster diffusional dynamics. In the equilibrium simulations described in this study, we observed that small molecule metabolite diffusion was reduced in the dense phase compared to the dilute phase, but there remains a need to account for nonequilibrium chemical potential gradients that arise from localization of catalyst to the dense phase. Such nonequilibrium simulations may also provide insight into time-dependent behaviors that emerge.

Prior work from our group has demonstrated that in *S. cerevisiae*, metabolic flux from pyruvate can be channeled away from ethanol production and toward AlsS by colocalizing AlsS with pyruvate kinase, the upstream enzyme in the pathway that produces pyruvate^30^. This spatial organization increased selectivity for acetoin over ethanol; however, the *in vivo* implementation of this strategy introduced several limitations. Specifically, fusion of the protein–peptide interaction domains necessary to recruit enzymes to the condensate in cells impaired enzymatic activity. Additionally, acetoin biosynthesis imposes a redox burden on the cellular chassis, as it results in a net depletion of NAD+, thereby disrupting intracellular redox balance and constraining overall pathway performance. These challenges associated with pathway reconstruction *in vivo* led us to pursue an *in vitro* approach at the same metabolic branchpoint. Rather than increasing local pyruvate availability to AlsS through upstream enzyme colocalization and substrate channeling, we leveraged the Laf1n IDR to directly partition pyruvate into condensates. Integrating these complimentary strategies, substrate channeling via enzyme colocalization and metabolite enrichment via phase separation, could enable the rational design of condensates that both concentrate small molecule substrates and direct metabolic flux toward desired products *in vivo*. Combining these insights could enable design of condensates that enrich small-molecule metabolites and channel substrate flux to product *in vivo*.

## Conclusions

Here, we developed a generalizable computational-to-experimental platform technology to improve biocatalytic productivity by coupling enzyme colocalization with small-molecule metabolite partitioning. This pipeline accounts for pathway-specific characteristics to select IDR sequences for building condensates with tailored physicochemical properties, informed by molecular dynamics simulation. Our integrated design framework exemplifies how computational methods, including deep learning, can be applied to accelerate the design-build-test-learn cycle for engineered biomolecular condensates.^31,32^ These rationally designed biomolecular condensates enable simultaneous enrichment of pathway enzymes and key metabolites, resulting in increased apparent specific activity, catalytic efficiency, final acetoin titers, and improved selectivity at metabolic branchpoints. More broadly, introducing spatial organization into biocatalytic systems via phase separation of engineered IDRs represents a powerful and extensible strategy for advancing biomanufacturing.

## Acknowledgements

We thank Dr. Cliff Brangwynne for providing access to microscopes. We thank Dr. Venu Vandavasi of the Princeton Biophysics Core Facility for training and support. We thank Dr. Paolo Arosio of the Institute for Chemical and Bioengineering at ETH Zurich for generously providing plasmids containing the Laf1n IDR sequence. Computational analyses were performed using the Princeton Research Computing resources at Princeton University.

This work was supported by the Princeton Biomolecular Condensate Program and the Air Force Office of Scientific Research (AFOSR) Multidisciplinary University Research Initiative (MURI, FA9550-20-1-0241 to J.L.A) and partially supported via National Science Foundation (NSF) through the Princeton University (PCCM) Materials Research Science and Engineering Center (DMR-2011750) to J.A.J. A.G. was supported by a Princeton Presidential Research Fellowship. V.J. is supported by NSF GRFP (DGE-2039656) and a Gordon Wu Fellowship, as well as additional funding provided by the Andlinger Center for Energy and the Environment and the High Meadows Environmental Institute Hack Award for Water and the Environment. M.T.W. was supported by the NSF GRFP (DGE-1656466). We thank members of the Avalos and Joseph labs for valuable discussions and feedback throughout this project.

## Author contributions

A.G., V.J., J.A.J., and J.L.A. conceived of the study. K.S., H.T. and V.J. designed and constructed plasmids. A.G., V.J., and C.D. designed and performed protein purification protocols. J.X. characterized constructs with confocal microscopy. A.G. performed enzyme kinetic studies, circular dichroism spectroscopy, partition coefficient measurements, and titer assays. V.J. conducted computational simulations and experimental validation for partitioning. V.J. and M.T.W. developed the branchpoint flux continuum model. J.A.J. and J.L.A. supervised the project. K.S., V.J., J.A.J. and J.L.A. wrote the manuscript and created the figures. All authors reviewed and approved of the final manuscript.

## Methods

### Plasmid construction

Genes encoding acetolactate synthase^39^ (AlsS) and acetolactate decarboxylase^47^ (AlsD) from *Bacillus subtilis* were codon-optimized for expression in *Escherichia coli*, synthesized, and cloned into the Genewiz pET-15b vector with an ampicillin resistance marker. Plasmids containing the N-terminal intrinsically disordered domain (IDR) of Laf1 from *Caenorhabditis elegans* (residues 1–168) were generously gifted from the lab of Paolo Arosio. Fusion constructs were built from restriction digest cloning, using enzymes BamHI-HF(NEB), NheI-HF (NEB), NotI-HF(NEB), AgeI-HF(NEB), and XhoI (NEB). All oligos and primers were purchased from Integrated DNA Technologies (IDT). Codon optimization was performed through IDT and subsequently purchased from Twist Bioscience.

Cloned plasmids were transformed into NEB^®^ Turbo *E. coli* competent cells, plated on Luria-Bertani (LB) plates containing 50 μg/mL ampicillin, and incubated at 37°C overnight. Single colonies carrying the correct plasmid constructs were identified by colony PCR using OneTaq® Hot Start Quick-Load® 2X Master Mix (NEB), and plasmids were purified from overnight culture in LB containing 50 μg/ml ampicillin at 37°C. All cloned plasmids were verified by Sanger sequencing (Genewiz) or Whole Plasmid sequencing (Plasmidsaurus).

### Protein expression and purification

Recombinant protein production was performed using *E. coli* BL21(DE3) cells harboring plasmid constructs. Cells were initially cultured overnight at 37°C in 10 mL of LB supplemented with 50 μg/mL ampicillin in 50 mL conical tubes. Subsequently, a 1:1000 dilution of this overnight culture was used to inoculate 1 L of fresh LB medium containing 100 ug/mL ampicillin. Cultures were grown at 37°C until the optical density at 600 nm (OD600) reached 0.4–0.8, at which point protein expression was induced with 0.5 mM IPTG. After induction, cells were further incubated at 19°C for an additional 20 hours and then harvested by centrifugation at 7,500 × g for 20 min at 4°C.

The cell pellets obtained were resuspended in Tris-buffered saline (pH 7.6) at a volume of 10 mL per liter of original culture. Cell disruption was achieved by flash-freezing the resuspended cell droplets directly in liquid nitrogen, followed by mechanical grinding using a CryoMill system (Spex Sample Prep). Grinding was conducted over 14 cycles, each comprising 2 min of grinding at an impact frequency of 13 cycles per second, interspersed by 3 min cooling intervals.

The resulting frozen cell powder was thawed on ice in lysis buffer (100 mM Tris pH 8.0, 150 mM NaCl, 5 mM imidazole, and 5% glycerol supplemented with 1 mM PMSF, 2 mg/mL DNase, and 100 µL of a commercial protease inhibitor cocktail) in 5% of the initial culture volume. After thawing, cell lysates were clarified by centrifugation at 12,000 × g for 30 min at 4°C. The clarified lysate was then collected into 50 mL conical tubes.

For protein purification, the clarified lysates were loaded at a flow rate of 1.8 mL/min onto columns packed with 2.5 mL (50% suspension) of Cytiva TALON Superflow resin, pre-equilibrated with a binding buffer. Loading was performed in a cold room at 4°C using a Minipuls 3 peristaltic pump (Gilson). Columns were washed extensively with 40–50 column volumes of binding buffer, followed by protein elution using elution buffer (binding buffer supplemented with 250 mM imidazole).

Purification buffers used were: Washing Buffer 1 (100 mM Tris, 300 mM NaCl, 10 mM imidazole, pH 8.0), Washing Buffer 2 (100 mM Tris, 300 mM NaCl, 20 mM imidazole, pH 8.0), and Elution Buffer (100 mM Tris, 300 mM NaCl, 250 mM imidazole, pH 8.0). Throughout the purification process, 30 µL aliquots were collected for sodium dodecyl sulfate–polyacrylamide gel electrophoresis (SDS–PAGE) analysis at each step.

To remove excess imidazole from the eluted proteins, dialysis was performed using Spectra/Por 1 Dialysis Membrane tubing with a molecular weight cutoff of 6–8 kDa. The proteins were dialyzed first in 1 L dialysis buffer (300 mM NaCl, 20 mM HEPES) for 2 hours. The dialysis buffer was then replaced with 1 L of fresh buffer, and dialysis continued for an additional 24 hours at 4°C.

Following dialysis, proteins were concentrated by centrifugation in 10-minute cycles at maximum speed using a Sorvall Legend XTR Benchtop centrifuge (Thermo Scientific™) equipped with 15 mL Centricon® concentrators (Millipore) with appropriate molecular weight cutoffs matching each protein. Subsequently, the proteins underwent size-exclusion chromatography (SEC) using a Hiprep™ HR 16/60 Sephacryl™ 200 column equilibrated with Buffer A (50 mM Tris pH 8.0, 150 mM NaCl) on an ÄKTA pure FPLC system (GE Healthcare®). SEC was monitored by UV absorbance at 280 nm. Fractions enriched with the target proteins were collected and immediately utilized for enzymatic assays.

### Circular Dichroism (CD)

Circular dichroism measurements were performed on a spectropolarimeter (Tokyo, Japan), equipped with a Peltier system for temperature control in a 1 mm path length quartz cuvette. All spectra were recorded at 25 °C, with a 2 nm bandwidth of the incident light and a scan speed of 50 nm min^−1^. The baseline was recorded and subtracted from the protein spectrum for every sample scanned. The protein concentration was 10 μg/mL for AlsS, AlsD and Laf1n fusions in phosphate buffer (5 mM, pH 6.5). At least three scans were collected and averaged and analyzed with DichroWeb.

### Microscopy

To confirm the presence of droplets, stock protein solutions were diluted to a final concentration of 20 μM in 30 mM Tris buffer (pH 7.5) with either 20 mM NaCl and 2M NaCl. Solutions were left to sediment for 20 minutes at 25°C or 37°C. Widefield microscopy was performed in a Nikon Eclipse Ti2 with a 100x oil objective lens.

Additional imaging of AlsS, AlsS, Laf1n–AlsS and Laf1n–AlsD were performed by diluting stock protein solution in 30 mM Tris (pH 7.5), 20 mM NaCl to a final protein concentration of 500 nM. Solutions were supplemented with either 5% v/v or 20% v/v PEG-8000. After 20 minutes of sedimentation at 25°C, droplets were imaged on a Yokogawa CSU-X1 confocal spinning disk microscope with 60x oil immersion lens. All samples were prepared using a Cellvis 384-well, #1.5 cover glass bottom plate.

### Enzyme activity assays

For the activity assay of AlsS (either free or fused to Laf1n), a previously reported^48^ solution containing 20 mM sodium pyruvate, 0.2 mM ThDP, 10 μM FAD, and 10 mM MgCl_2_ in 100 μL of Tris buffer (100 mM KH_2_PO_4_, pH 7) was prepared. 1 μM of enzyme was added to start the reaction. The reaction mixture was maintained at 37 °C for 15 min and then quenched by the addition of 5 μL of 4 M H_2_SO_4_. The subsequent decarboxylation of acetolactate into acetoin was conducted by incubation at 60 °C for 15 min. The color was developed with the addition of 90 μL of 0.5% (w/v) creatine and 90 μL of 5% (w/v) α-naphthol (in 2.5 M NaOH, freshly prepared) followed by incubation at 60 °C for 15 min. The resulting product was cooled for another 15 min at room temperature and measured at 530 nm. One specific unit of AlsS activity was defined as the amount of enzyme required to produce 1 μmol of acetoin per minute. Each determination was run at least in triplicate.

Activity of AlsD was determined by addition of 1 μM AlsD to 20 mM α-acetolactate, 0.2 mM ThDP, 10 μM FAD, and 10 mM MgCl_2_ in 100 μL of Tris buffer (100 mM KH_2_PO_4_, pH 7) reaction mixture. The activity of AlsD was determined as described for AlsS except for acidification. The concentration of acetoin produced by AlsD was measured against a standard curve by using acetoin. One unit of AlsD activity corresponds to the formation of 1 μmol of acetoin per milligram of total protein per minute.

Then, we estimated the catalytic performance of both enzymes regarding the two-step cascade reaction involving the conversion of pyruvate to acetoin. The reaction mixture contained sodium pyruvate (50 mM), 0.5 mM ThDP, 10 μM FAD and 10 mM MgCl_2_ in 0.5 mL of MES buffer (pH = 6.5). The reaction was initiated by the addition of the enzymes at a fixed enzyme loading of 0.1 U mL^−1^ and at a mass enzyme ratio of AlsS/AlsD of 4:1. All the reactions were carried out at 37°C for 30 min with at least three replicates. The reaction was terminated by adding 25 μL of 6 N H_2_SO_4_. Acetoin concentration was measured through absorbance as above.

### Determination of kinetic parameters

For kinetic parameter determination, commercially available sodium pyruvate (Sigma Aldrich) was used. For chemical synthesis of α-acetolactate, 10 µL of ethyl 2-acetoxy-2-methylacetoacetate is mixed with 1 mL of 0.1 M NaOH for 30 min at 37 °C, and then buffered with 1 mL of phosphorus phosphate (pH 6.0, 0.2 M).^49^ To quantify the yield of α-acetolactate, 10 µL of ethyl 2-acetoxy-2-methylacetoacetate (1 g/mL, 95%) was incubated with 1 mL of 0.1 M NaOH at 37 °C for 30 minutes. The reaction was subsequently buffered with 1 mL of 0.2 M phosphate buffer at pH 6.0 and allowed to proceed for a total volume of 4 mL. A 500 µL aliquot of the reaction mixture was then mixed with 900 µL of colorimetric reagent solution composed of 1% 1-naphthol and 0.1% creatine in 1 N NaOH, followed by heating at 60 °C for 15 minutes to decarboxylate α-acetolactate to acetoin. After cooling at room temperature for 15 minutes, absorbance was measured at 530 nm.

To determine acetoin concentration, 10 µL of the above mixture was diluted into 990 µL of water (1:100 dilution) prior to absorbance measurements. Absorbance values (A_530_) from three replicates were averaged, and acetoin concentration was calculated using the Beer–Lambert law with an extinction coefficient of 1.7 × 10⁴ M⁻¹·cm⁻¹.

The average absorbance at 530 nm from three technical replicates was 0.382. Based on the Beer–Lambert law and accounting for the 1:100 dilution, the concentration of acetoin in the undiluted sample was estimated to be 2.25 × 10⁻³ mol/L. Given that 0.5 mL of the 4 mL reaction volume was analyzed, the total amount of acetoin, and thus α-acetolactate, was estimated to be 9.0 × 10⁻⁶ mol, with an approximate yield of 13.7%.

The apparent Michaelis–Menten constants (*K*_M_) and maximum reaction rates (*V*_max_) of AlsS and AlsD, as well as their respective Laf1n fusion constructs, were determined using the enzyme activity assays described above under varying concentrations of their respective substrates: pyruvate for AlsS and α-acetolactate for AlsD. For AlsS and its Laf1 fusion, pyruvate concentrations varied from 1 to 20 mM, whereas for AlsD and its Laf1 fusion, α-acetolactate concentrations ranged from 0.008 to 1.75 mM. The resulting data were fitted to the Michaelis–Menten model using non-linear regression in Python using scipy. Parameter estimation was based on the best fit of initial reaction velocity as a function of substrate concentration, yielding apparent *K*_M_ and *V*_max_ values for each enzyme construct.

### Identification of Laf1n

In determining sequences likely to sequester ATP, we constructed a library of ATP-dependent DEAD-box RNA helicase primary sequences from UniProtKB. ALBATROSS^27^, a deep learning method was used to identify intrinsically disordered domains for each protein primary sequence. After discarding folded domains, and ranking sequences by radius of gyration to determine phase separation propensity, we serendipitously saw that the pI of these sequences was elevated. Thus, the same ATP-binding sequences were likely to recruit small organic acids such as pyruvate and α-acetolactate. The fraction of basic residues was calculated for each IDR in the library and Laf1N was chosen as broadly representative of the dataset.

### Development of Mpipi substrate parameters

To represent biomolecular condensates in molecular simulation, to make timescales and length-scales more tractable, we coarse-grain the system using a 1-bead-per-amino acid model. Interactions are described through the linear combination of bonded and nonbonded energies. We use the Mpipi-Recharged parameterization scheme as a jumping off point^52^.

The Mpipi-Recharged model describes bonded energies with a harmonic potential, nonbonded electrostatic energies with the Yukawa potential, and nonpolar interactions with the Wang–Frenkel potential. We assume charged interactions dominate pyruvate and α-acetolactate, as both are short conjugate bases of oxyacids that carry a -1 formal charge, and so small molecules were parameterized to be compatible with Mpipi-Recharged, which has been benchmarked on such charge-dominant systems.

To determine the pairwise coefficients for the Yukawa potential, parameterization followed a similar method as described by Emelianova et. al^61^. Briefly^62–64^, protein parameters were from the IDP forcefield AMBER ff99SBws, and ions or waters were parameterized with TIP^65^ with a final concentration of 150 mM NaCl. Trajectories were run in GROMACS 2023.3^66^. Umbrella sampling was performed on pairs of each amino acid and small molecule, using 40 windows, spaced at 50 pm from 0.1 nm to 2 nm. For each run, molecules were restrained in the *x* and *z* direction with a positional restraint of 1 J/mol-pm^2^ while the ligand was pulled in the y-direction with force 6 J/mol-pm^2 67^. Particle-mesh Ewald summation using a Coulombic cutoff of 1 nm was used to calculate the electrostatic contributions^68^. Wang–Frenkel^69^ *ε* and *μ* values were calculated based on well depth and area from PMFs averaged across replicates from 3 independent thermal seeds. Wang–Frenkel *σ* values were calculated from Van der Waals volume. The Yukawa *A* values were determined as described in Tejedor et al.^52^ then scaled by the pKa of each small molecule. One pyruvate or α-acetolactate maps onto one bead.

The coarse-grained parameters were validated by comparing contact frequencies between a single Laf1n IDR and pyruvate or acetolactate in Mpipi coarse-grained simulations and GROMACS all-atom simulations^70^, similar to the protein–small molecule contact frequency protocol reported previously^71^. The consensus clustered pose of each multidomain protein and 16 copies of the ligand were positioned randomly in a box with 10 nm sides. All-atom simulations were parameterized and constrained as above. The system was equilibrated for 50 ns first in the NVT ensemble and then in the NPT ensemble, using the Nose–Hoover thermostat and Berendsen barostat at target temperature of 300K and target pressure 1 bar. Each system was simulated for 0.5 µs. Analysis was performed as described above. For the coarse-grained simulations, the same initial configuration was used but all amino acid residues were represented as beads centered on the Cα coordinates and all small molecules are represented as single beads centered on each ligand’s center of mass. The structure was then minimized, equilibrated, and simulated in the NVT ensemble using Langevin thermostat at target temperature of 300K until the number of contacts in every frame stabilized after 100 ns.

### Multiscale modeling of multidomain Laf1n–AlsS and Laf1n–AlsD

Monomeric Laf1N**–**enzyme N-terminal fusions were computationally modeled using ColabFold^50,51^ (Supplemental Information 1). Catalytically activity AlsS exists in a tetramer; catalytically active AlsD exists in a dimer. To build the Laf1N**–**fused multimers, the monomeric Laf1N–enzyme fusion was superimposed on the crystallized folded domains of AlsS (PDB 4RJJ) and AlsD (PDB 5XNE). To equilibrate the intrinsically disordered domains, the folded domains were treated as rigid bodies, and the system was coarse-grained based on Cα coordinates and parameterized using the Mpipi-Recharged forcefield^33,52^. Each system was minimized using the fire algorithm, then equilibrated for 50 ns in the NVT ensemble at 300K with the Langevin thermostat, then production runs were begun for an additional 100 ns^53^. Contact frequency was measured between any IDR residue and the residues comprising the active site of each enzyme, where a contact is defined as any frame where any IDR residue is within 1.2*σ (where σ represents average distance between particle centers, corresponding to the deepest point within the attractive Wang-Frenkel well) of any residue on the active site. Time-lagged independent component analysis (tICA) was performed on coordinates from the trajectories to identify clusters of similar poses using k-means clustering, with convergence threshold ε = 10^−6.^. Python packages PyEmma^54^ and Deeptime^55^ were used to carry out tICA ^56^, and clustering was performed using DBScan through scikit-learn^57^.The most populated IDR pose was backmapped from Cα beads to all-atom representation, according to the previously described cg2all method^58^.

To construct and equilibrate the folded domains, substrates for each enzyme were positioned by homology to existing crystal structures: pyruvate in Laf1n–AlsS (PDB 6BD9)^59^ and α-acetolactate in Laf1n–AlsD (PDB 4BT3, where the secondary hydroxyl group on 2,3-Dihydroxy-2-methylbutanoic acid was converted to a ketone in PyMOL)^60^. These poses were minimized in Rosetta using FastRelax and induced-fit local refinement of ligand poses was carried out using RosettaLigand on the ROSIE server^31,32^. The BioChemical Library was used to generate 200 ligand conformers and 200 independent ligand/protein docked structures were produced. The ligand-bound enzymes were then aligned to the rigid body folded domains from the consensus pose from coarse-grained molecular dynamics simulation to connect the backmapped IDRs to the all-atom ligand-bound folded domain poses.

### Direct coexistence slab simulation of IDRs and small molecules

All coarse-grained direct coexistence simulations in the slab geometry were conducted using LAMMPS (version Aug 29 2024)^72^. Simulation rendering was performed using OVITO^73^. Protein systems were equilibrated, replicated to include 125 chains, and compressed in the NPT ensemble using the Langevin thermostat (T=150 K, τ_T_ = 10 ps) and the Berendsen barostat (P=700 atm, τ_P_ = 10 ps). The simulation box is then expanded in one dimension to a slab for a total protein density of 0.1 g/cm^3^. NVT simulation is performed on the slab for 200 ns of equilibration and 500 ns production. For simulations of multidomain proteins with folded domains, consensus poses as determined above were coarse-grained and the folded domains are treated as rigid bodies. For simulations with small molecules, parameterized small molecules were inserted into the simulation box at an equimolar ratio to protein molar concentration prior to equilibration and production runs. Dense and dilute phase boundaries were determined through stationary points and inflection points of a super-Gaussian fit to the block-averaged^74^ density profile along the expanded axis of the slab. Critical temperatures were calculated using the law of coexistence densities and critical densities are calculated using the law of rectilinear diameters^33^. Small molecule partition coefficients were determined by the ratio of the density of small molecules within the protein dense phase to the density of small molecules within the protein dilute phase.

Dynamic properties were evaluated as described by Garcia & Joseph^36^. Briefly, in accordance with NIST best practices^37^, isotropic boxes of each protein were prepared at the same density as the dense or dilute phase from direct coexistence simulation. After equilibration, diffusion constants were determined using the mean-square displacement method and corrected for finite-size effects. Viscosities were determined using the Green–Kubo approach. Properties were calculated for the isotropic dense and dilute phases separately, at equivalent small molecule densities.

### Partitioning of pyruvate into Laf1n condensates (Experimental)

To evaluate the partitioning behavior of pyruvate within Laf1n-based biomolecular condensates, 160 mM sodium pyruvate was added to 50 μL of phase-separated Laf1n – Laf1n constructs prepared in Tris buffer (25 mM, pH 7.5) to protein concentration of 20 μM. The mixture was incubated briefly to allow equilibration, then subjected to centrifugation at 12,000 rpm for 45 minutes at 4°C to separate the dense and dilute phase (50 μL). Following phase separation, the dense phase was carefully isolated and resuspended in 50 μL of Tris buffer (25 mM, pH 7.5). Both the dense and dilute fractions were then supplemented with 1 μM AlsS and incubated under standard reaction conditions as previously described. After completion of the AlsS-catalyzed reaction, the reaction mixtures were subjected to a decarboxylation step at 60°C for 15 minutes to convert α-acetolactate to acetoin. Acetoin levels were quantified using a colorimetric assay based on the reaction with creatine and α-naphthol, as described previously, allowing for the indirect assessment of pyruvate partitioning based on reaction product accumulation.

### Development of reaction–diffusion competition model

Model equations take the form of the modified Helmholtz equation, as described in Castellana et. al^35^. We introduce a small molecule substrate or intermediate partition coefficient *K*_S, I_ that describes the fold-change in the rate of substrate replenishment inside the clustered enzymes versus outside the cluster. See Supplementary Equations for the functional form of each equation.

Constant parameters for the model are as follows: cluster radius was assumed to be 1/10 of the total system radius; enzyme catalytic activity was assumed to be constant in and out of the cluster; each enzyme at a branchpoint possesses the same catalytic activity of 10 1/μM-s^75^; all small molecule metabolite diffusion constants were assumed to be spatially homogenous and equal to 100 μm^2^/s^76^; the base substrate regeneration rate was taken to be three orders of magnitude larger than enzymatic consumption to eliminate substrate limitations. Variable parameters include enzyme recruitment strength, metabolite partitioning strength, and total enzyme number density; these parameters are denoted in the figure legend.

### Titer measurement in introduced branchpoint

To measure the pyruvate flux to acetoin over ethanol, we introduced a competing cascade reaction to AlsS/AlsD pathway with pyruvate decarboxylase (PDC) from *S. cerevisiae* (MedChemExpress Cat. No.: HY-P2796) and alcohol dehydrogenase (Adh1p) from *S. cerevisiae* (Sigma-Aldrich Cat. No.: 9031-72-5). An equal number of units of PDC as AlsS or Laf1 – AlsS was added to the same cascade reaction mix as above (PDC + AlsS/AlsD and PDC + Laf1 – AlsS/Laf1 – AlsD), and the reaction was allowed to proceed overnight. Acetoin production was assayed through the same colorimetric protocol as described above, where an aliquot of the reaction solution was taken and reacted with creatine and α-naphthol. Ethanol production was measured through addition of 1.5 mM NAD+ and a three-fold excess of alcohol dehydrogenase (0.3U/mL), then monitoring the NADH fluorescence spectra (excitation 330 nm and emission 460 nm) over the course of 15 minutes.

## Supplementary information

### Supplementary figures

**Figure S1:**
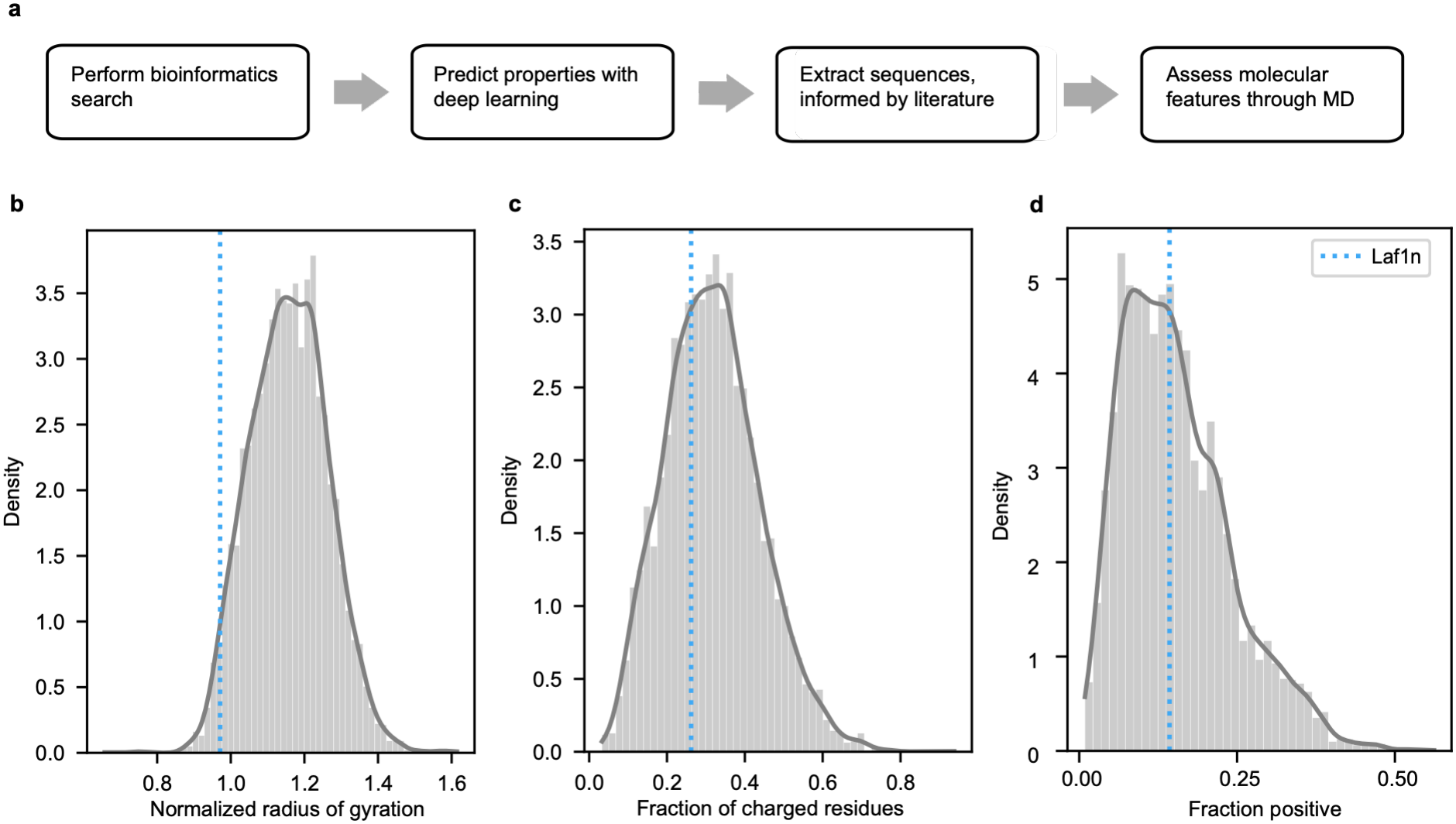
Computational approach classifies Laf1n as likely to form droplets that partition pyruvate. We employed (a) a bioinformatics workflow on amino acid sequences of IDRs in enzymes of interest (here, ATP-dependent RNA helicases) to predict properties of these IDRs through the deep-learning method ALBATROSS and apply predicted properties (radius of gyration, end-to-end distance, fraction of charged residues) to identify putative primary sequences that would form condensates with overall charge favorable to partitioning in small, charged oxyacids such as pyruvate and α-acetolactate. One such property is radius of gyration (*R*_g_), normalized by the *R*_g_ of an analytical Flory random coil of the same number of amino acids. A lower *R*_g_ corresponds with higher self-interaction, which correlates with propensity for phase separation; (b) depicts a histogram of normalized *R*_g_ calculated over the dataset. To account for charge complementarity to substrate of interest, Laf1n possesses an average fraction of charged residues (c) but an above-average fraction of positive residues (d). Properties are calculated over a 6190-sequence set, from 3878 enzymes in UniProt.

**Figure S2:**
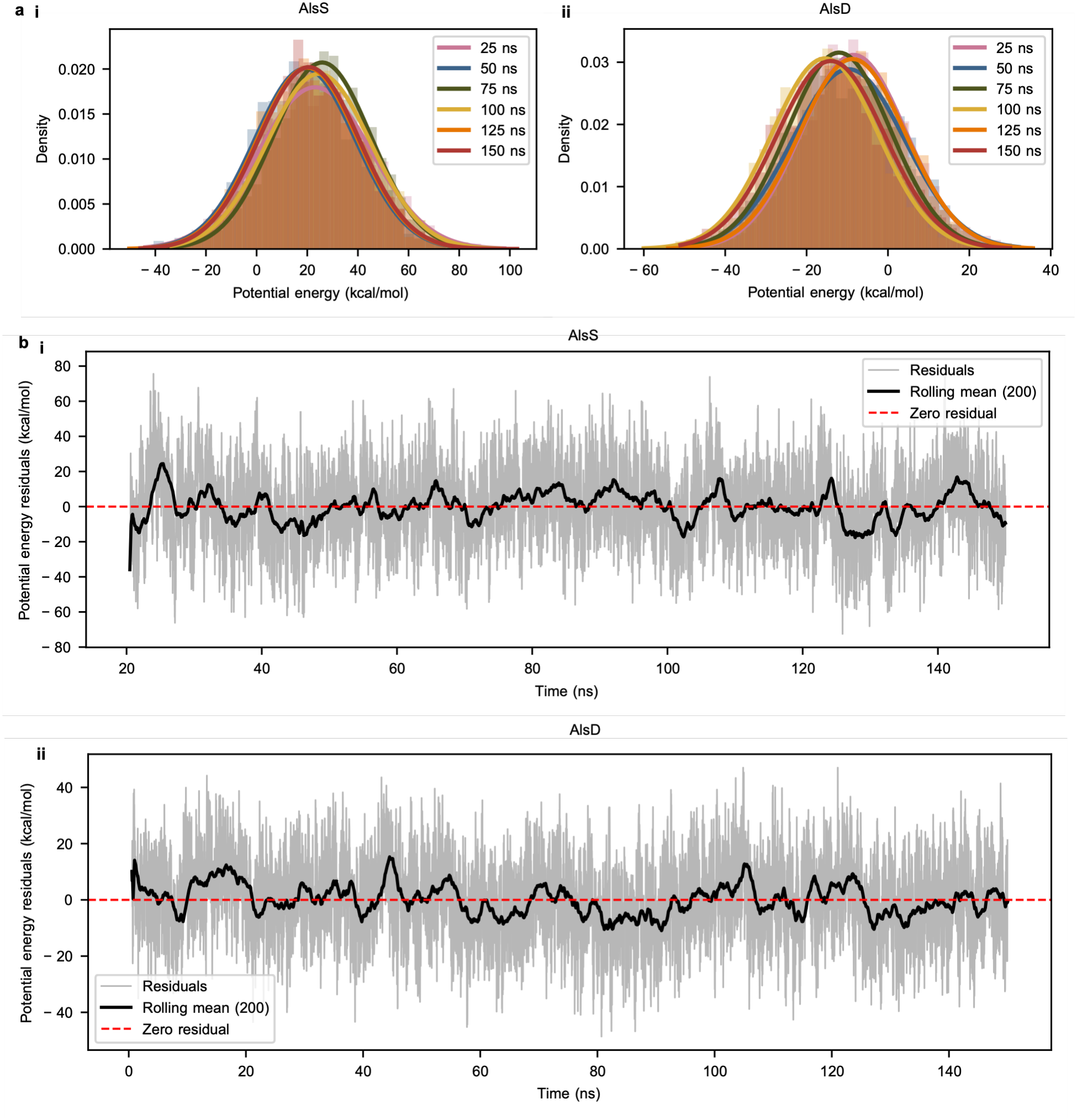
Multi-scale single-chain simulations are well equilibrated. In single-chain NVT simulations, after equilibration, (a) the distribution in potential energy was observed between time-decorrelated blocks for both (i) AlsS and (ii) AlsD. Distributions averaged over each block show little variance, indicating that simulations are well equilibrated. (b) The potential energy residuals from the mean are shown for (i) AlsS and (ii) AlsD, where the bolded line represents the rolling mean across 200 simulation frames and the red dashed line represents zero deviation from the mean over the entire production run.

**Figure S3:**
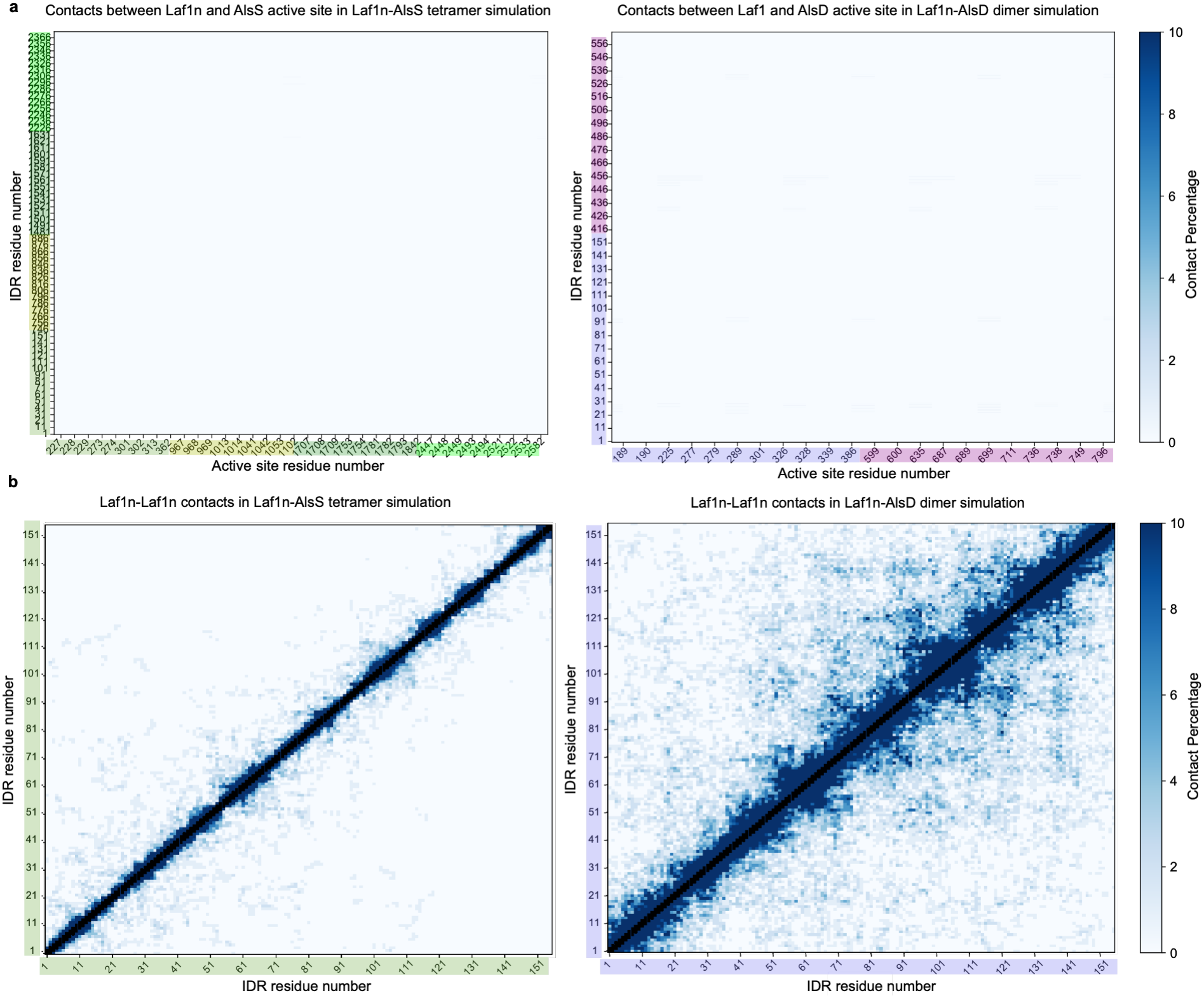
The Laf1n IDR primarily self-interacts. (a) In residue-resolution MD simulation, Laf1n was not observed to interact with either enzyme active site upon fusion to AlsS or AlsD. (b) In the same simulations, the majority of Laf1n contacts are to other regions in Laf1n. The black diagonal line represents bonded interactions, which are not counted as contacts.

**Figure S4:**
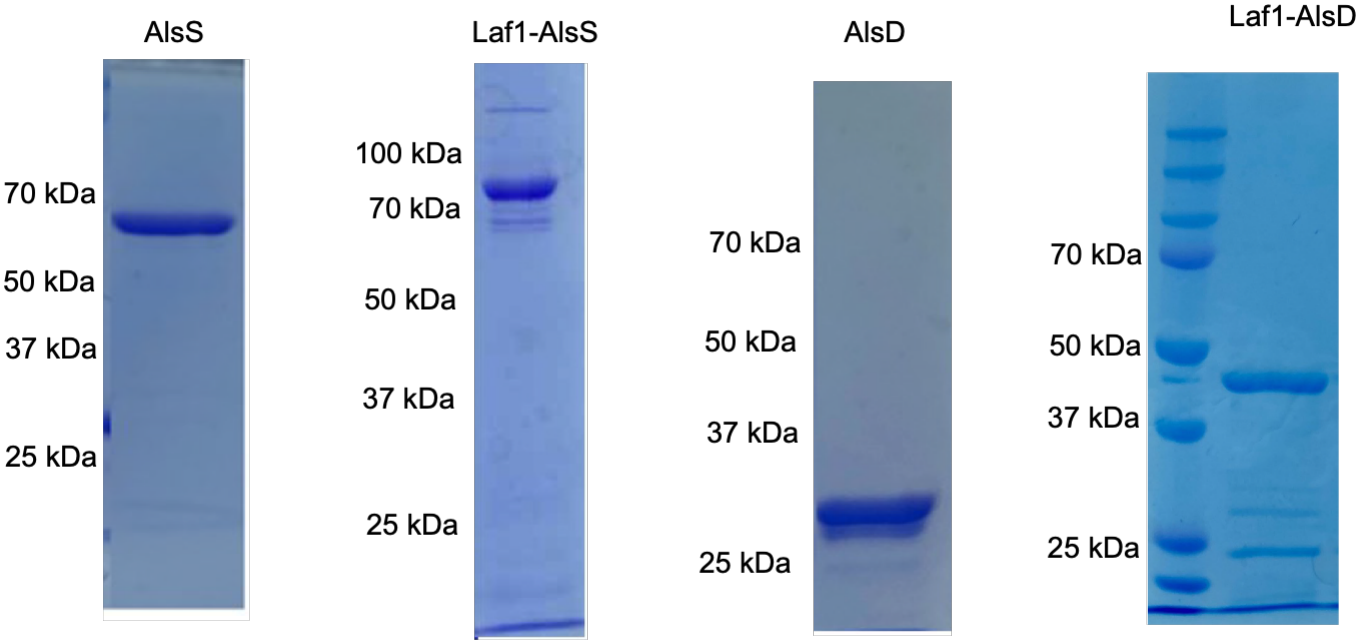
SDS Page gel for purified AlsS, Laf1n–AlsS, AlsD, Laf1n–AlsD.

**Figure S5:**
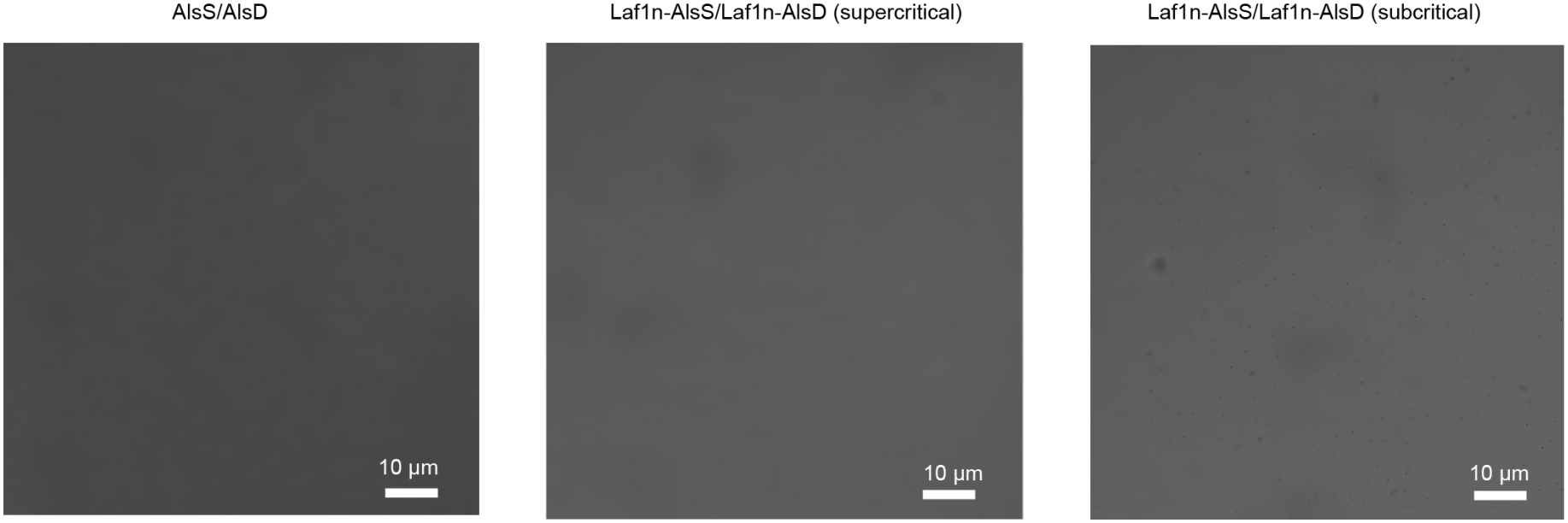
Even when fused to Laf1n, acetoin cascade enzymes do not form droplets at elevated NaCl and temperature conditions. With and without Laf1n fusion, in 2M NaCl and at 37°C, no droplets are observed in widefield microscopy. For comparison, a subcritical image of Laf1n-AlsS and Laf1n-AlsD, taken in 20 mM NaCl buffer after incubation at 25°C.

**Figure S6:**
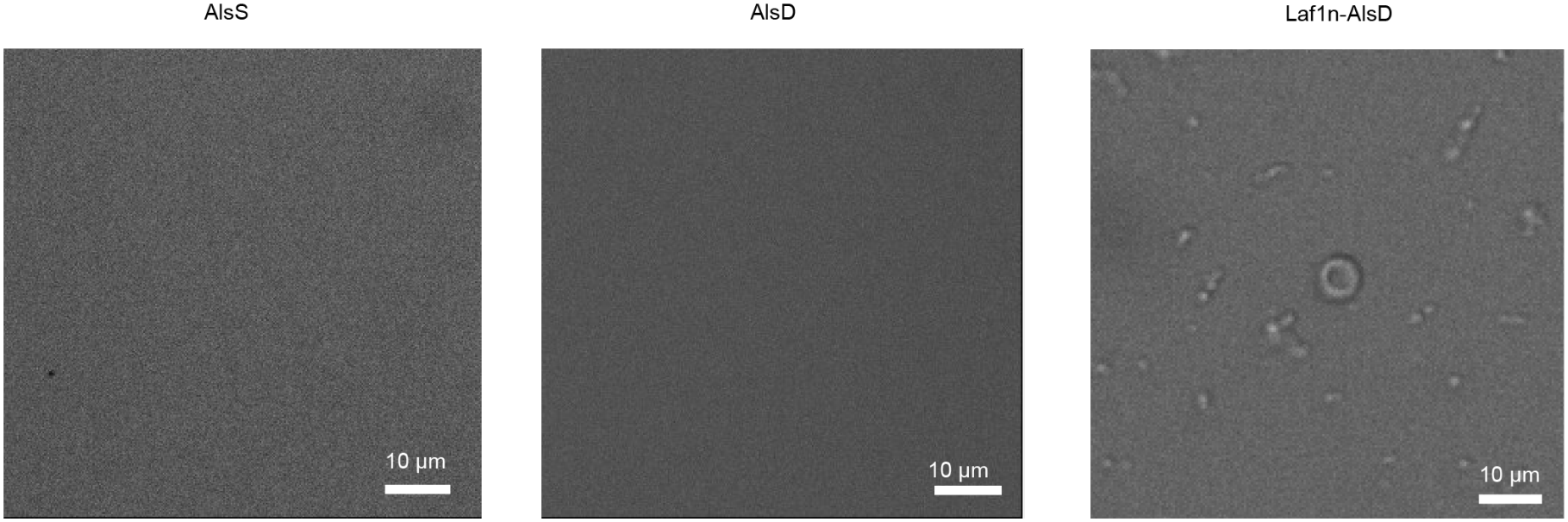
Without Laf1n fusion, acetoin cascade enzymes do not form droplets. Without Laf1n fusion for both AlsS (left) and AlsD (right) in 20 mM NaCl and at 25°C, no droplets are observed in confocal microscopy. Representative Laf1n-AlsD image in subcritical conditions for comparison purposes shown.

**Figure S7:**
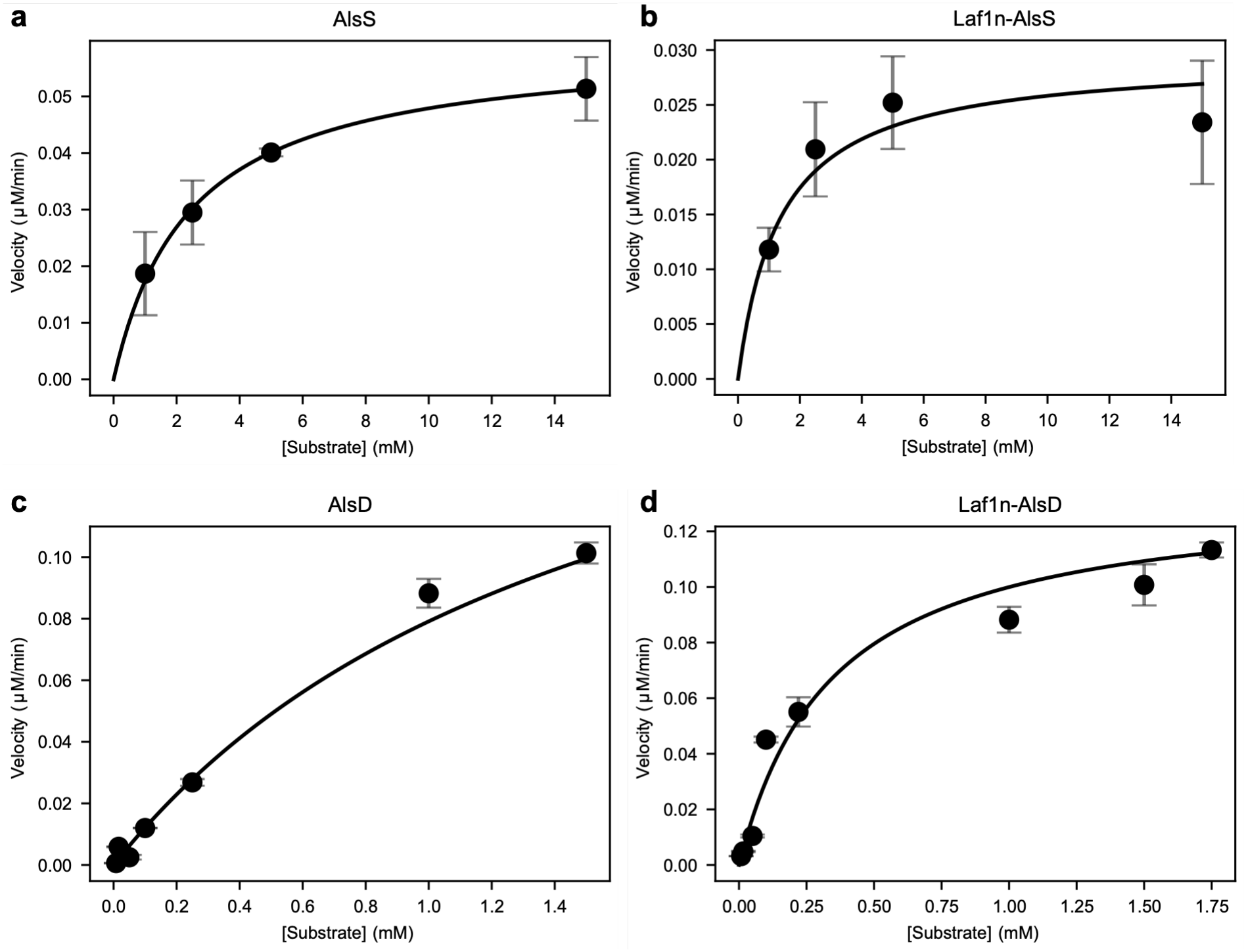
Steady-state kinetics of AlsS and AlsD, with and without Laf1n fusion. Using pyruvate as substrate, Michaelis–Menten kinetics were determined for AlsS (a) and Laf1n–AlsS (b). Using α-acetolactate as substrate, Michaelis–Menten kinetics were determined for AlsD (c) and Laf1n–AlsD (d).

**Figure S8:**
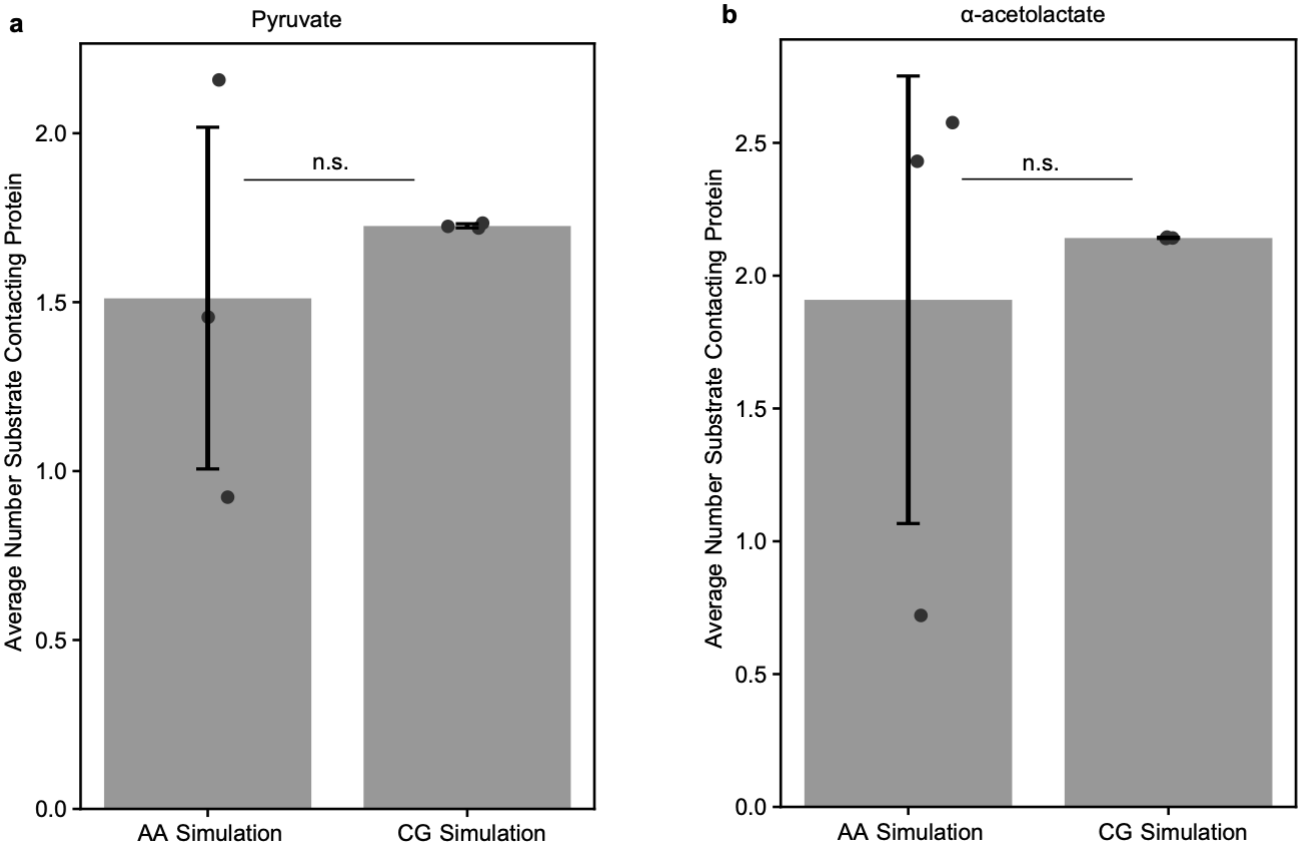
Number of Laf1n protein contacts to pyruvate or α-acetolactate are largely consistent between all-atom and coarse-grained simulation methods. Using a 12:1 molar ratio of small molecule metabolite to protein residue, the observed number of interactions does not significantly differ between all-atom resolution and residue-resolution coarse-grained simulations for (a) pyruvate and (b) α-acetolactate. Statistical significance was calculated with a Student’s t-test, block-averaging over three thermally independent trajectories; n.s. indicates p>0.05.

**Figure S9:**
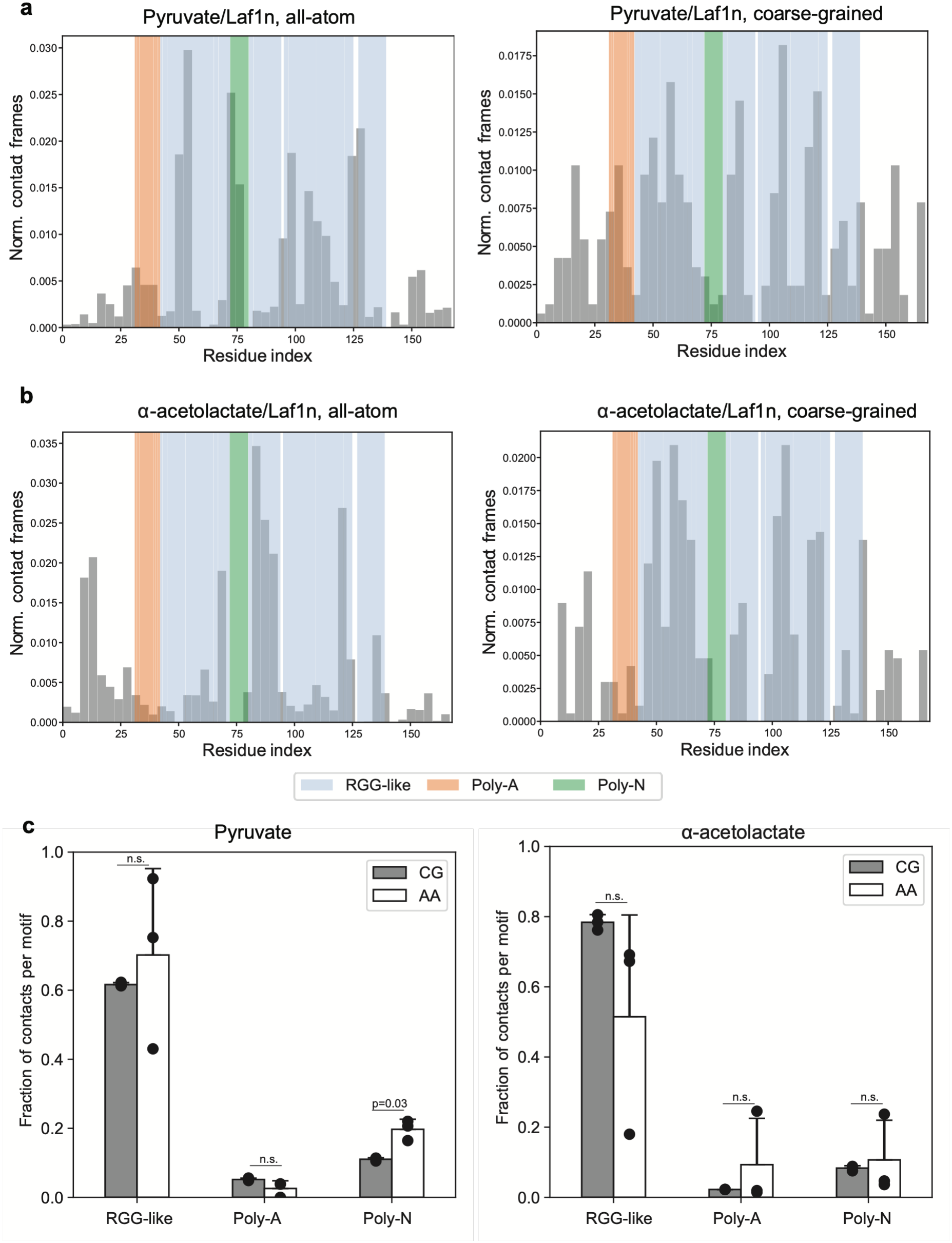
Contacts between pyruvate and α-acetolactate fall primarily into identified motif regions. In simulations of a molar excess of small molecule metabolite and Laf1n, distribution of the frequency in which a given protein residue is interacting with the small molecule is calculated and normalized such that the total area is equal to 1. For pyruvate in (a, left) all-atom and (a, right) coarse-grained simulations, representative spatial distributions show the majority of contacts occurring in RGG-like motifs. Similarly, for α-acetolactate, (b, left) all-atom and (b, right) coarse-grained simulations, again the majority of contacts occur in RGG-like motifs. The average fraction of contacts per motif region across three independently thermalized replicates is shown in (c). Statistical significance was calculated using a two-way ANOVA, where p>0.05 is denoted as not significant (n.s.).

**Figure S10:**
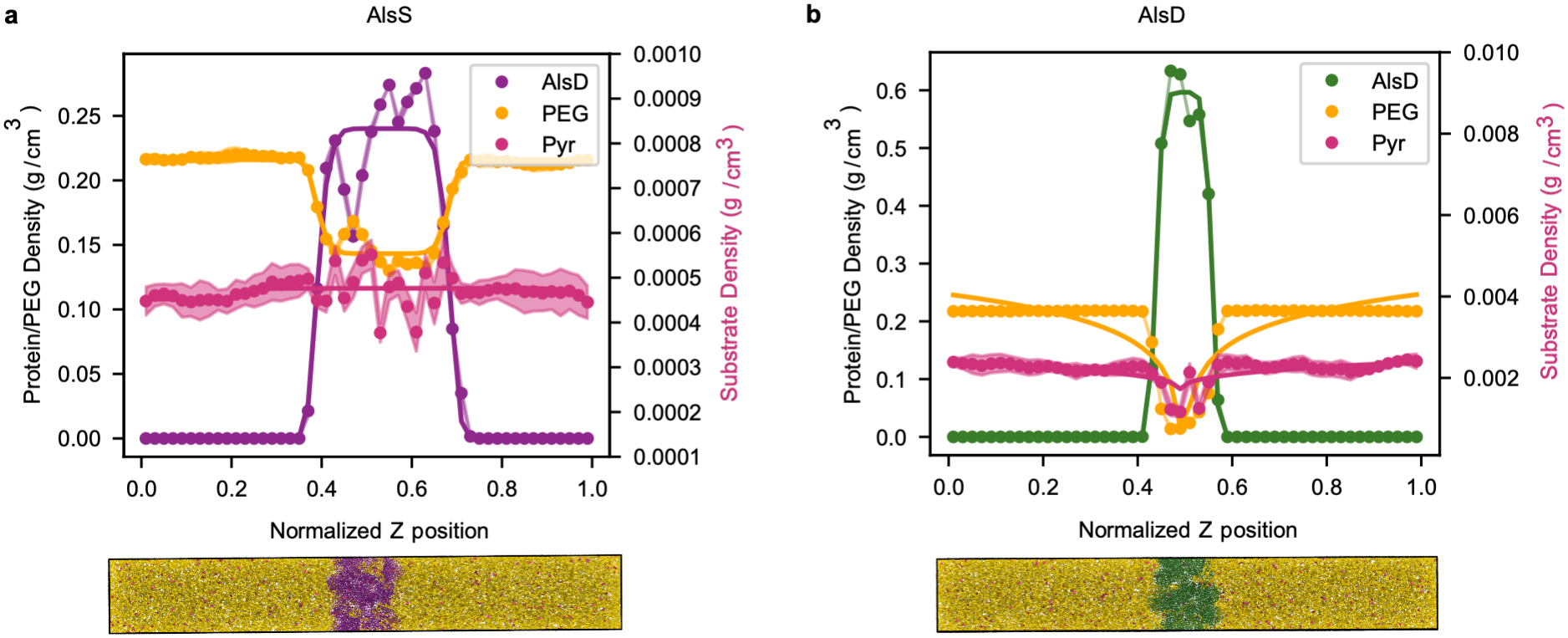
Crowding-induced condensates do not preferentially partition pyruvate. In residue-resolution molecular dynamics simulation with 20% v/v PEG and enzyme folded domains, a protein-rich phase and a PEG-rich phase was observed. Neither phase selectively partitioned pyruvate when composed of (a) AlsS or (b) AlsD.

## Kinetic model notes

Virginia Jiang

(Dated: July 2026)

### SUPPLEMENTAL EQUATIONS FOR CLUSTER MODEL

#### A. Variables

This section is an extension of the continuum model developed by Castellana and colleagues for modeling small molecule metabolites within a system of radius *R_0_* that are generated or consumed by enzymes with a definable spatial distribution at steady state. Castellana et. al modeled 1) a linear cascade with nonenzymatic intermediate degradation and 2) a branchpoint at an intermediate. We model a branched pathway where the substrate *S_0_* is enzymatically converted to either an undesired intermediate *I_C_* and undesired product *P_C_* via enzymes *E_C,1_* and *E_C,2_*, or a desired intermediate *I_B_* and desired product *P_B_* via enzymes *E_B,1_* and *E_B,2_*. We assume enzymes are unsaturated and thus follow first-order rate kinetics. We sought to probe behavior when there is a locally elevated concentration of enzymes *E_B,1_* and *E_B,2_* colocalized with substrate *S_0_* and *I_B_*, while competitor enzymes remain uniformly dilute. Variable enzyme concentration is described with the parameter *ν*, which describes the ratio of the number density inside the cluster to the total number density for each enzyme *i*:

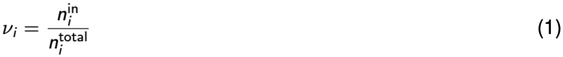

Variable substrate distribution that can be set through the partition coefficient *Kj* for each small molecule j:

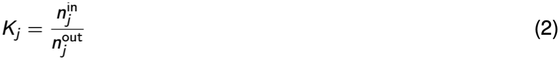

In a real system, there would likely exist multiple clusters, but here we assume the distance between clusters is much larger than *R_0_* in order to only consider the single-cluster case to impose a spherical symmetry.

We assume no azimuthal or colatitudinal variation in concentration. All equations therefore take the general form of the steady-state second order differential equation, where *D* represents the diffusion constant and *Φ_j_* represents the position-dependent concentration of molecule j in the system (*S*, *I_B_*, *I_C_*):

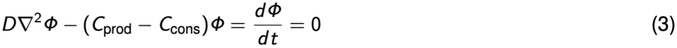

with solution:

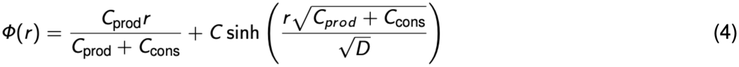

Where the rate production C_prod_ is as:

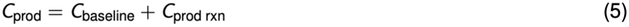

and the rate of consumption C_prod_ follows

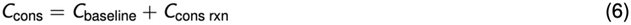

we next set to define the position-dependent rates of metabolite production or consumption,

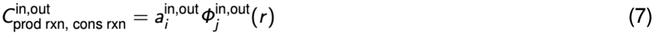

We assume there is some basal rate of substrate generation defined by a constant coefficient a_0_ in order to maintain steady state, such that the rate of baseline production outside is equal to 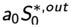 and inside is given by 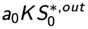. The baseline rate of production of intermediate *I_i_* in the dilute phase 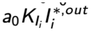; baseline production inside the dense phase is given by 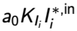.

Enzyme catalytic efficiencies 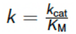 are setable for each enzyme. Rates of enzymatic activity for each enzyme *i* for each j small molecule inside and out of the cluster are given by:

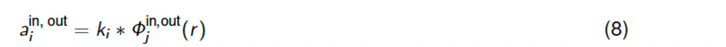

*C* is some constant to be solved for with boundary conditions.

### Boundary Conditions

For each small molecule j in the system (S, *l_B_, l_c_):*

1. Continuity at condensate interface (r = *R_r_)*

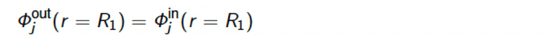

2. Flux continuity at condensate interface (r = RJ

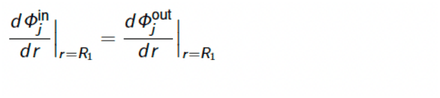

### B. Model equations

For substrate: Inside

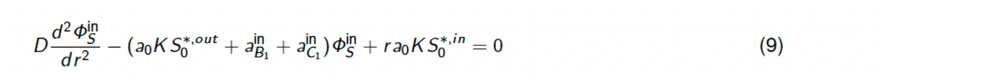

Outside

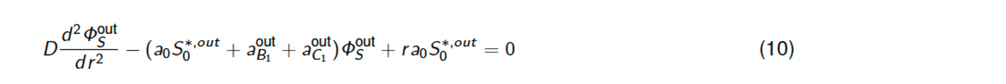

For intermediate B or C: Inside

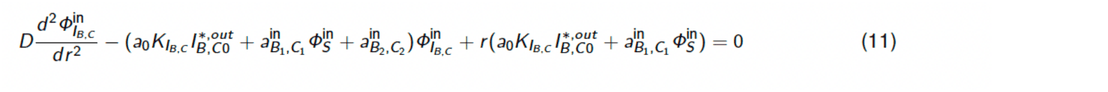

Outside

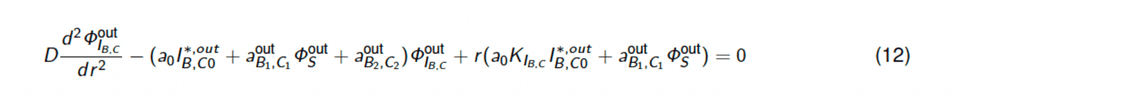

### c. observables

Performance is measured in terms of efficiency ɛ, or the ratio of the rate of generation of product *P_B,C_* Over the system volume to the total supply rate of substrate *S_0_*. For *ɛ_B_*:

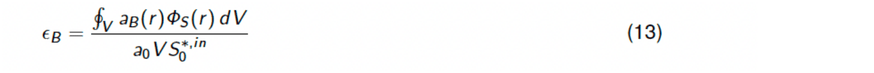

Selectively *χ* is defined as the fraction of metabolic flux diverted to the product of interest *P_B_*

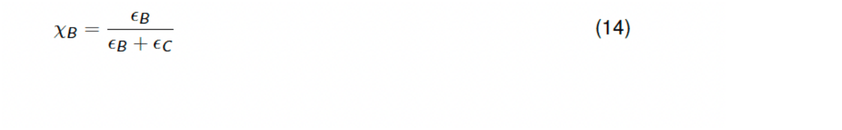

## Supplementary Tables

**Supplementary Table 1:**
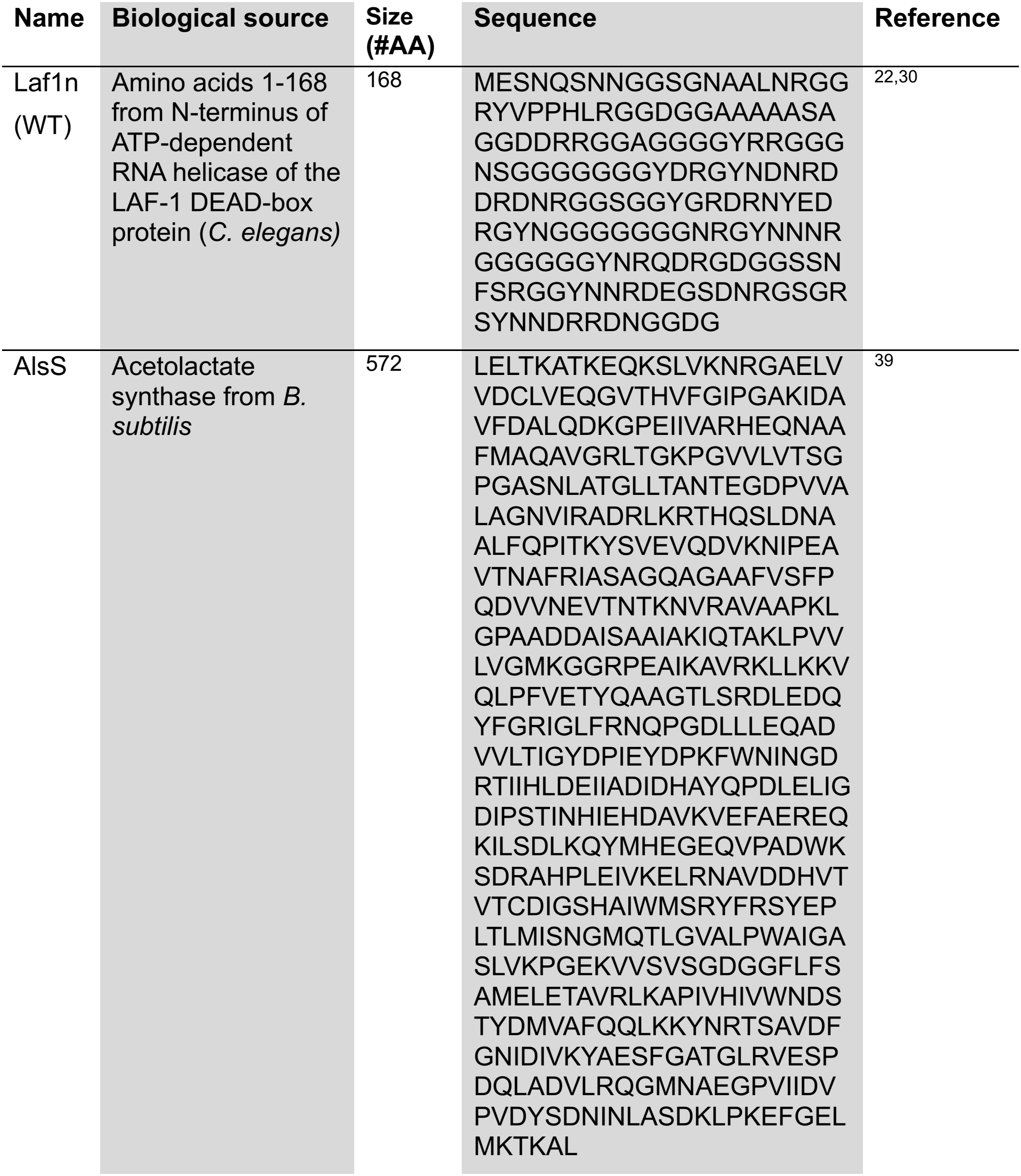
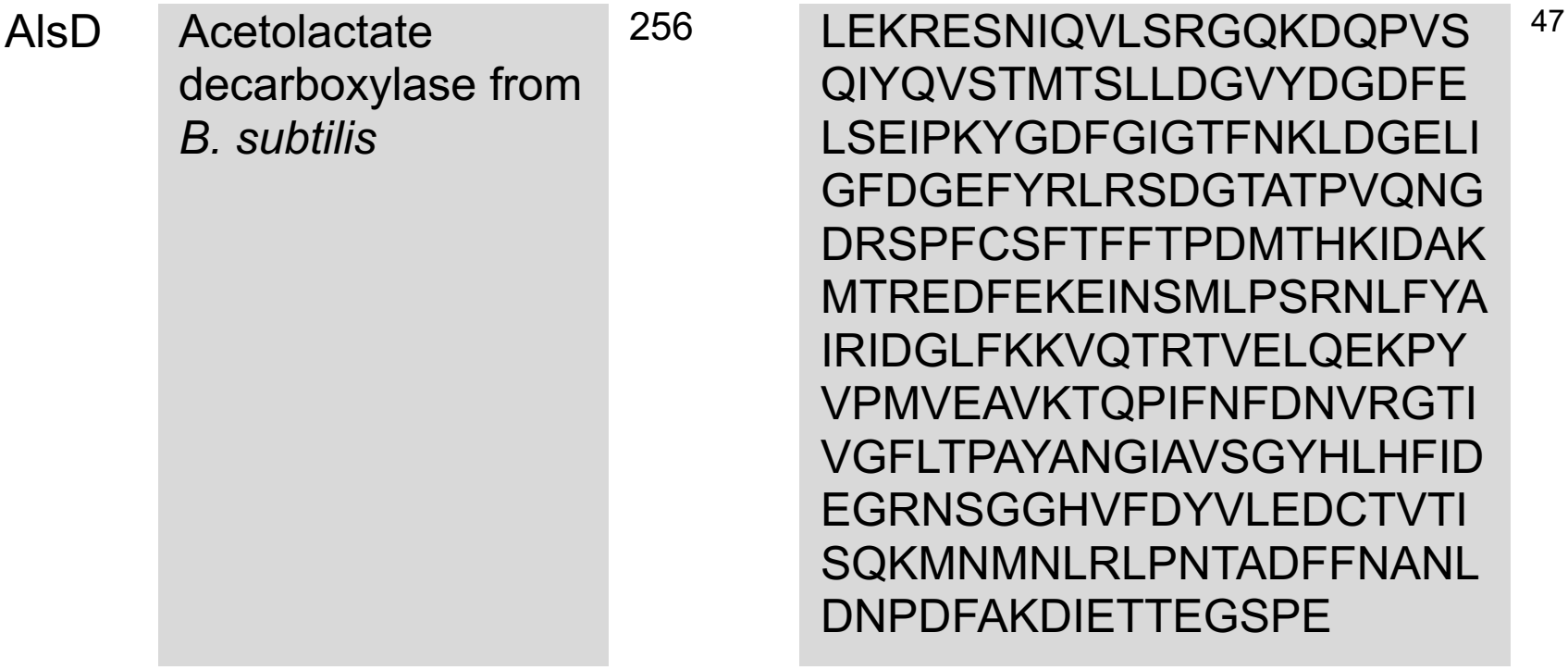
Amino acid sequences used in this study.

| **Name** | **Biological source** | **Size (#AA)** | **Sequence** | **Reference** |
|---|---|---|---|---|
| Laf1n (WT) | Amino acids 1-168 from N-terminus of ATP-dependent RNA helicase of the LAF-1 DEAD-box protein (*C. elegans)* | 168 | MESNQSNNGGSGNAALNRGGRYVPPHLRGGDGGAAAAASAGGDDRRGGAGGGGYRRGGGNSGGGGGGGYDRGYNDNRDDRDNRGGSGGYGRDRNYEDRGYNGGGGGGGNRGYNNNRGGGGGGYNRQDRGDGGSSNFSRGGYNNRDEGSDNRGSGRSYNNDRRDNGGDG | <sup>22,30</sup> |
| AlsS | Acetolactate synthase from *B. subtilis* | 572 | LELTKATKEQKSLVKNRGAELVVDCLVEQGVTHVFGIPGAKIDAVFDALQDKGPEIIVARHEQNAAFMAQAVGRLTGKPGVVLVTSGPGASNLATGLLTANTEGDPVVALAGNVIRADRLKRTHQSLDNAALFQPITKYSVEVQDVKNIPEAVTNAFRIASAGQAGAAFVSFPQDVVNEVTNTKNVRAVAAPKLGPAADDAISAAIAKIQTAKLPVVLVGMKGGRPEAIKAVRKLLKKVQLPFVETYQAAGTLSRDLEDQYFGRIGLFRNQPGDLLLEQADVVLTIGYDPIEYDPKFWNINGDRTIIHLDEIIADIDHAYQPDLELIGDIPSTINHIEHDAVKVEFAEREQKILSDLKQYMHEGEQVPADWKSDRAHPLEIVKELRNAVDDHVTVTCDIGSHAIWMSRYFRSYEPLTLMISNGMQTLGVALPWAIGASLVKPGEKVVSVSGDGGFLFSAMELETAVRLKAPIVHIVWNDSTYDMVAFQQLKKYNRTSAVDFGNIDIVKYAESFGATGLRVESPDQLADVLRQGMNAEGPVIIDVPVDYSDNINLASDKLPKEFGELMKTKAL | <sup>39</sup> |
| AlsD | Acetolactate decarboxylase from *B. subtilis* | 256 | LEKRESNIQVLSRGQKDQPVSQIYQVSTMTSLLDGVYDGDFELSEIPKYGDFGIGTFNKLDGELIGFDGEFYRLRSDGTATPVQNGDRSPFCSFTFFTPDMTHKIDAKMTREDFEKEINSMLPSRNLFYAIRIDGLFKKVQTRTVELQEKPYVPMVEAVKTQPIFNFDNVRGTIVGFLTPAYANGIAVSGYHLHFIDEGRNSGGHVFDYVLEDCTVTISQKMNMNLRLPNTADFFNANLDNPDFAKDIETTEGSPE | <sup>47</sup> |

**Supplementary Table 2:**
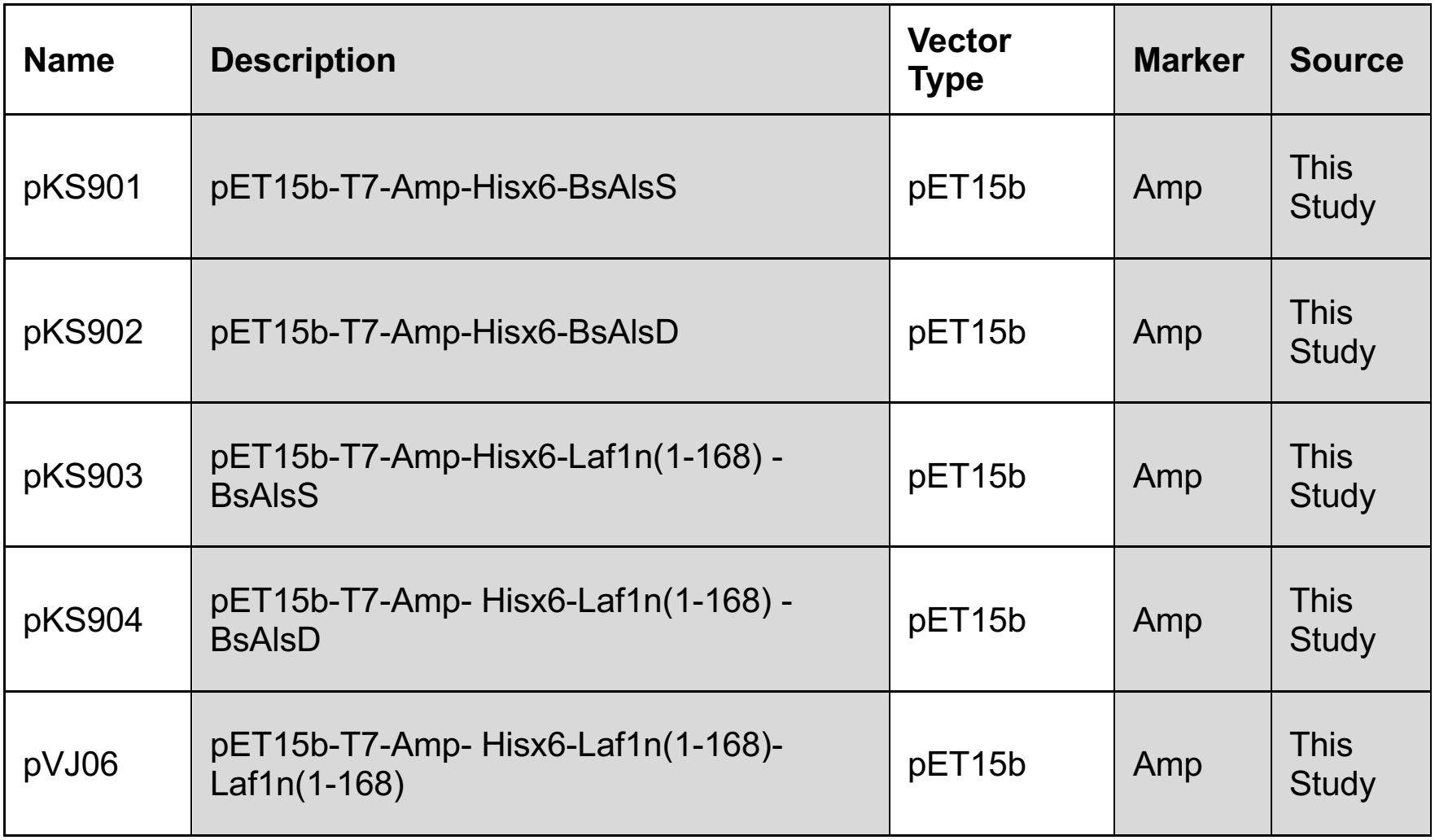
Plasmids used in this study.

