## Supplemental Information for "Design of biomolecular condensates to partition enzymes and metabolites for acetoin bioproduction"

[#] Corresponding Author: javalos@princeton.edu, jerellejoseph@princeton.edu

### Supplementary figures

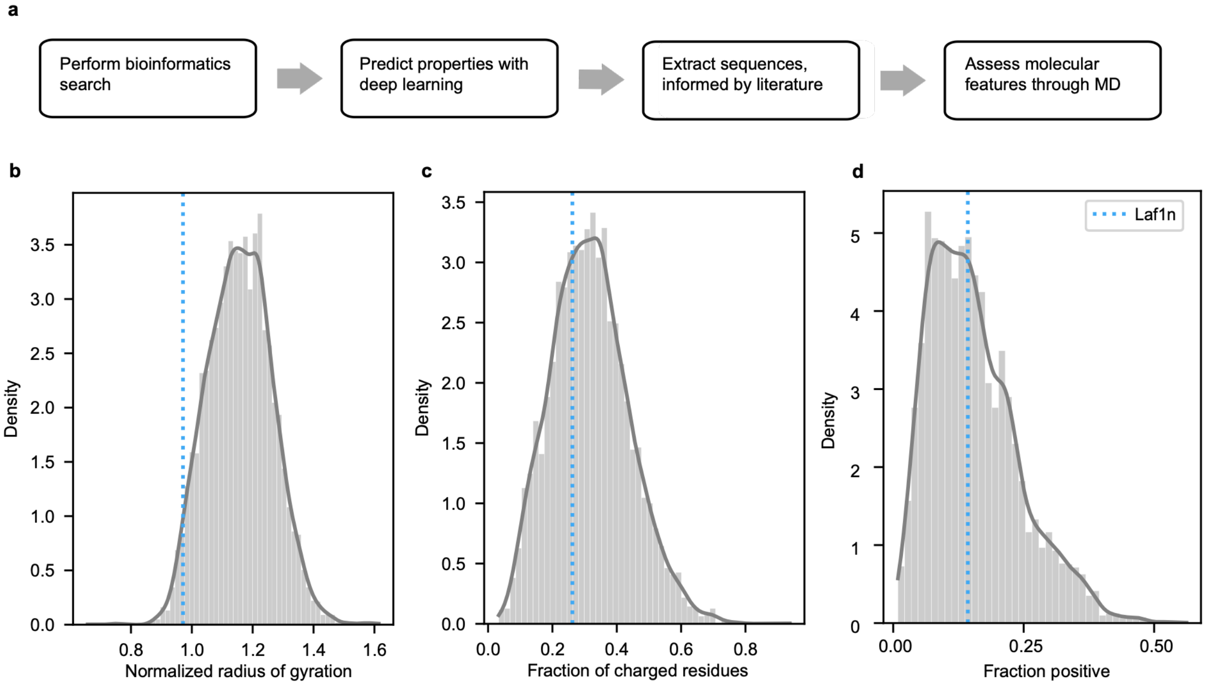


**Figure S1: Computational approach classifies Laf1n as likely to form droplets that partition pyruvate**. We employed (a) a bioinformatics workflow on amino acid sequences of IDRs in enzymes of interest (here, ATP-dependent RNA helicases) to predict properties of these IDRs through the deep-learning method ALBATROSS and apply predicted properties (radius of gyration, end-to-end distance, fraction of charged residues) to identify putative primary sequences that would form condensates with overall charge favorable to partitioning in small, charged oxyacids such as pyruvate and α-acetolactate. One such property is radius of gyration ($R_g$), normalized by the $R_g$ of an analytical Flory random coil of the same number of amino acids. A lower $R_g$ corresponds with higher self-interaction, which correlates with propensity for phase separation; (b) depicts a histogram of normalized $R_g$ calculated over the dataset. To account for charge complementarity to substrate of interest, Laf1n possesses an average fraction of charged residues (c) but an above-average fraction of positive residues (d). Properties are calculated over a 6190-sequence set, from 3878 enzymes in UniProt.

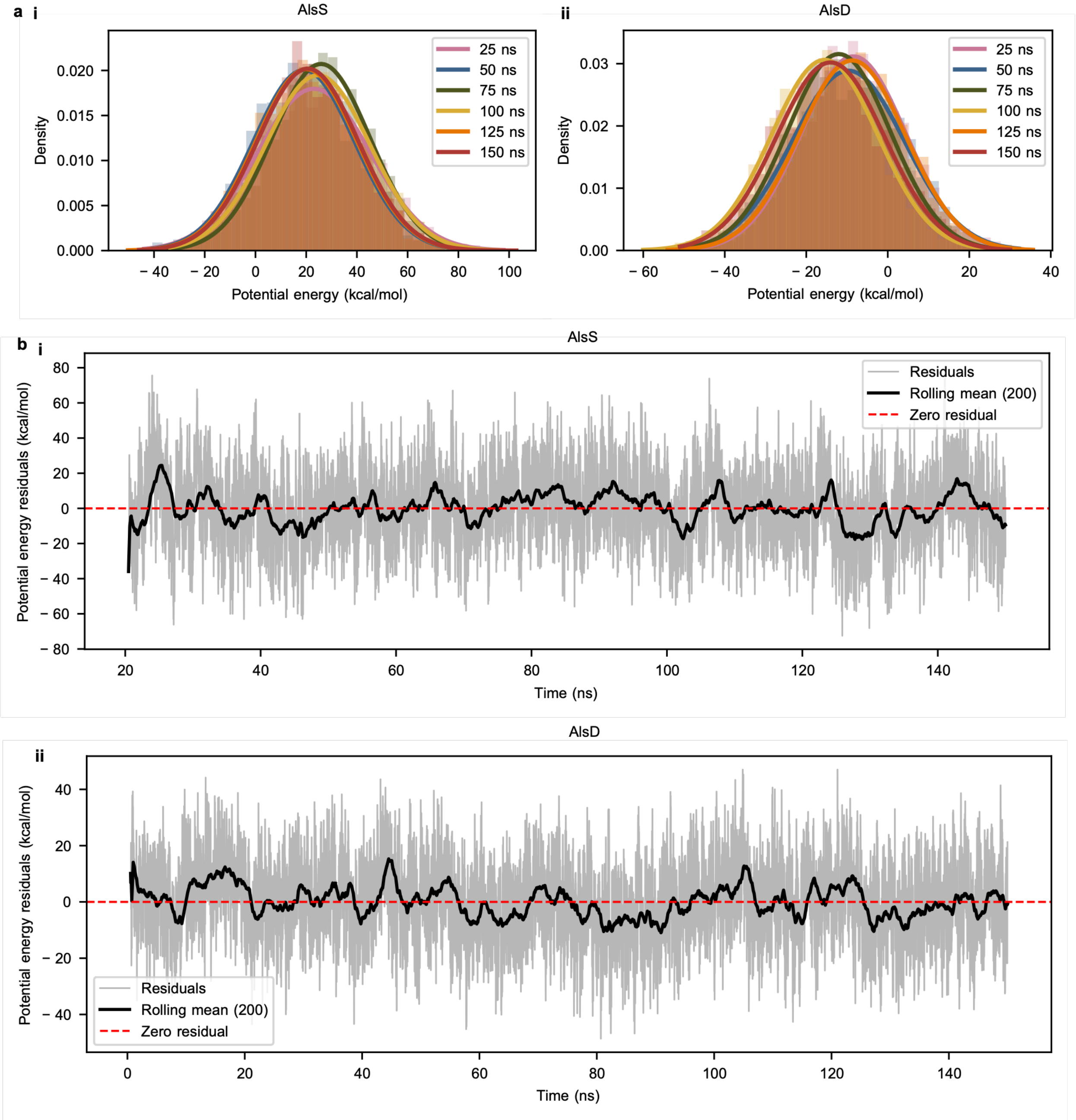


**Figure S2: Multi-scale single-chain simulations are well equilibrated.** In single-chain NVT simulations, after equilibration, (a) the distribution in potential energy was observed between time-decorrelated blocks for both (i) AlsS and (ii) AlsD. Distributions averaged over each block show little variance, indicating that simulations are well equilibrated. (b) The potential energy residuals from the mean are shown for (i) AlsS and (ii) AlsD, where the bolded line represents the rolling mean across 200 simulation frames and the red dashed line represents zero deviation from the mean over the entire production run.

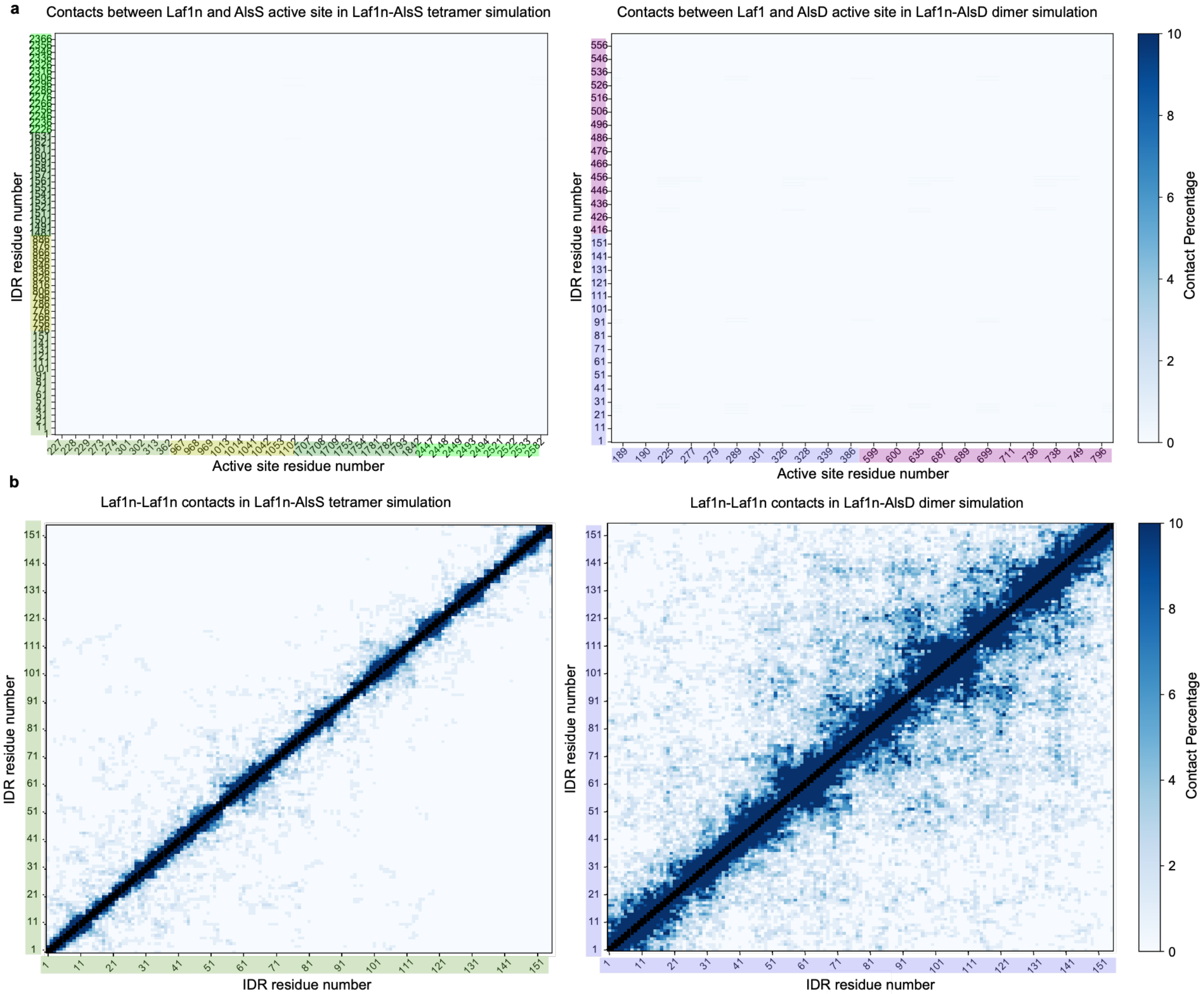


**Figure S3: The Laf1n IDR primarily self-interacts.** (a) In residue-resolution MD simulation, Laf1n was not observed to interact with either enzyme active site upon fusion to AlsS or AlsD. (b) In the same simulations, the majority of Laf1n contacts are to other regions in Laf1n. The black diagonal line represents bonded interactions, which are not counted as contacts.

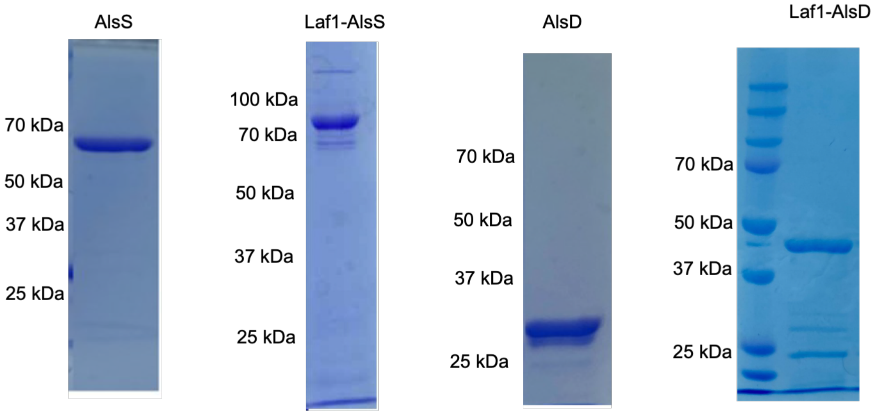


**Figure S4: SDS Page gel for purified AlsS, Laf1n–AlsS, AlsD, Laf1n–AlsD.**

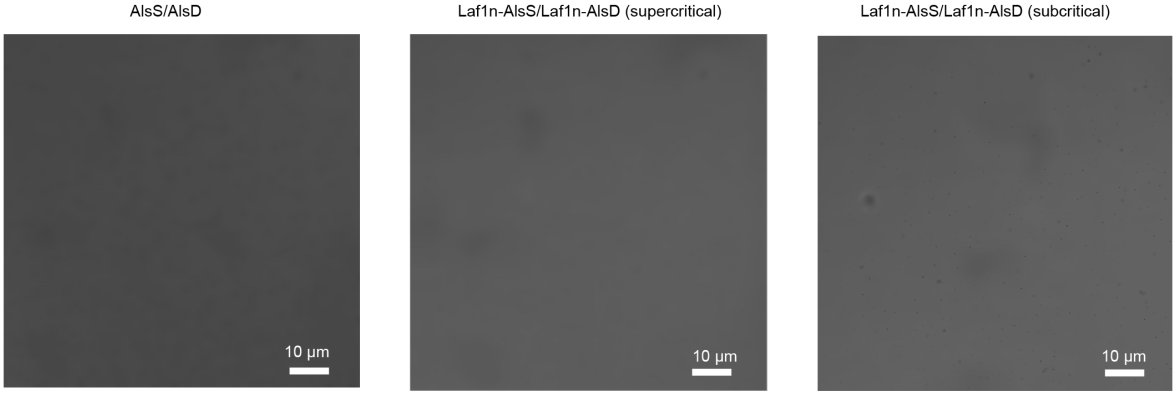


**Figure S5: Even when fused to Laf1n, acetoin cascade enzymes do not form droplets at elevated NaCl and temperature conditions.** With and without Laf1n fusion, in 2M NaCl and at 37°C, no droplets are observed in widefield microscopy. For comparison, a subcritical image of Laf1n-AlsS and Laf1n-AlsD, taken in 20 mM NaCl buffer after incubation at 25°C.

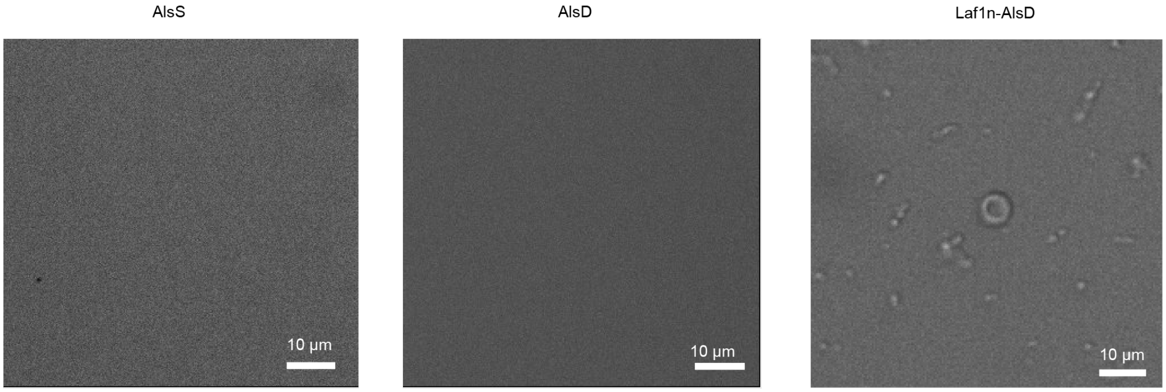


**Figure S6: Without Laf1n fusion, acetoin cascade enzymes do not form droplets.** Without Laf1n fusion for both AlsS (left) and AlsD (right) in 20 mM NaCl and at 25°C, no droplets are observed in confocal microscopy. Representative Laf1n-AlsD image in subcritical conditions for comparison purposes shown.

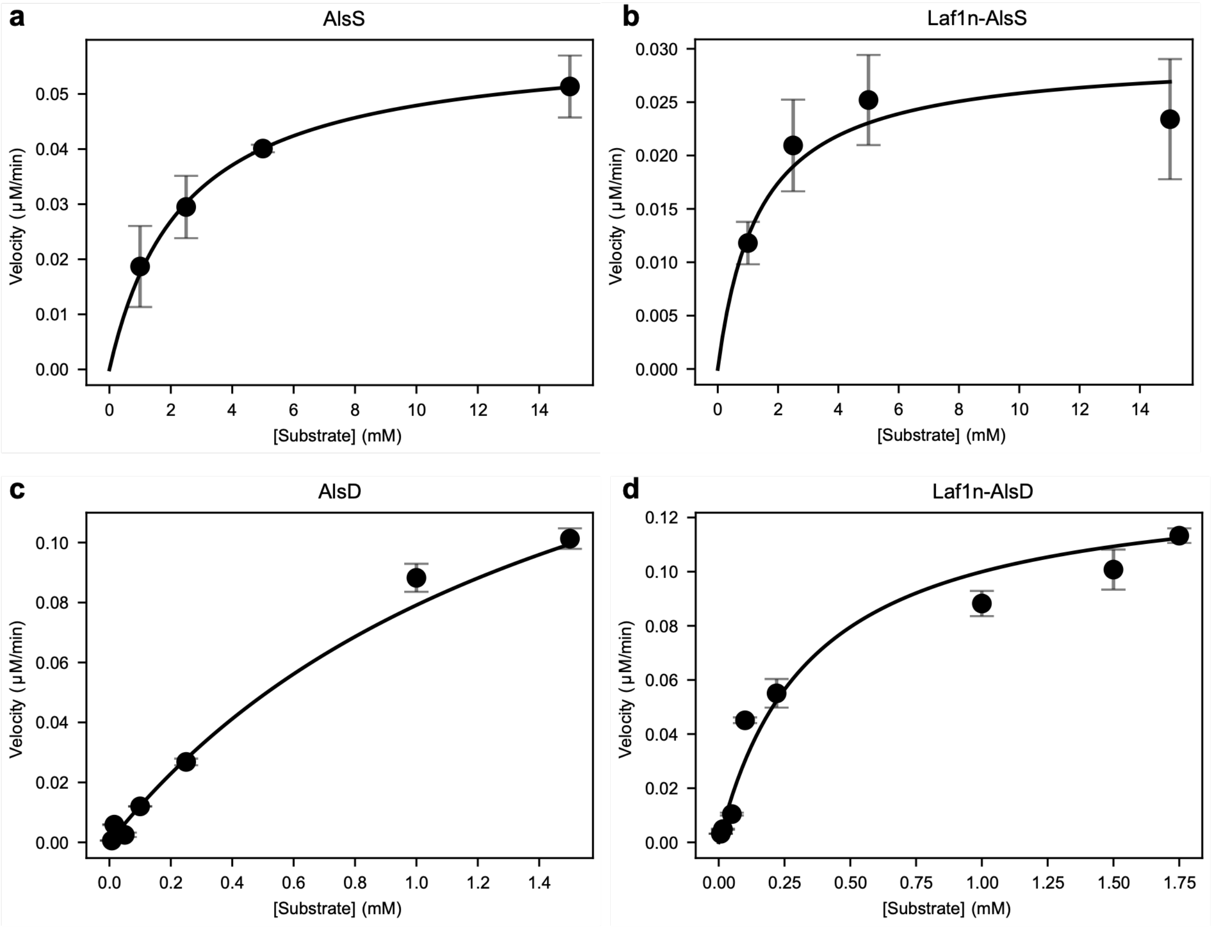


**Figure S7: Steady-state kinetics of AlsS and AlsD, with and without Laf1n fusion.** Using pyruvate as substrate, Michaelis–Menten kinetics were determined for AlsS (a) and Laf1n–AlsS (b). Using α-acetolactate as substrate, Michaelis–Menten kinetics were determined for AlsD (c) and Laf1n–AlsD (d).

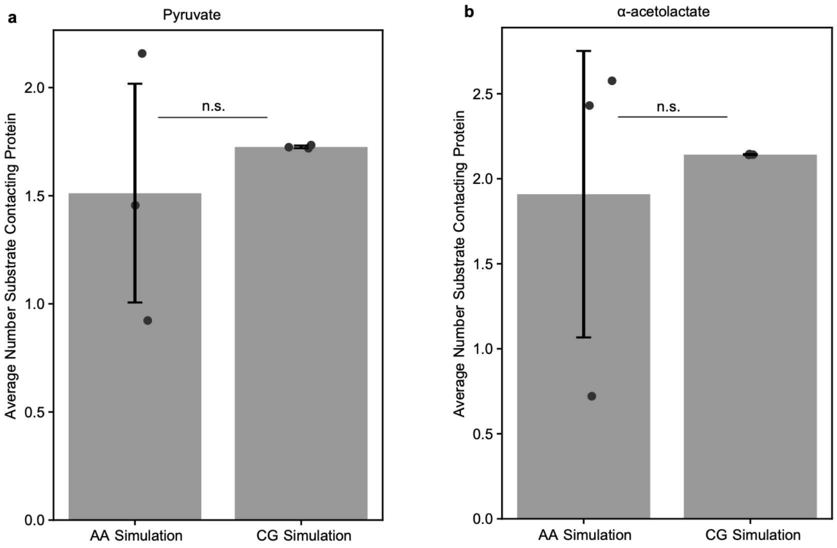


**Figure S8: Number of Laf1n protein contacts to pyruvate or α-acetolactate are largely consistent between all-atom and coarse-grained simulation methods.** Using a 12:1 molar ratio of small molecule metabolite to protein residue, the observed number of interactions does not significantly differ between all-atom resolution and residue-resolution coarse-grained simulations for (a) pyruvate and (b) α-acetolactate. Statistical significance was calculated with a Student’s t-test, block-averaging over three thermally independent trajectories; n.s. indicates $p>0.05$.

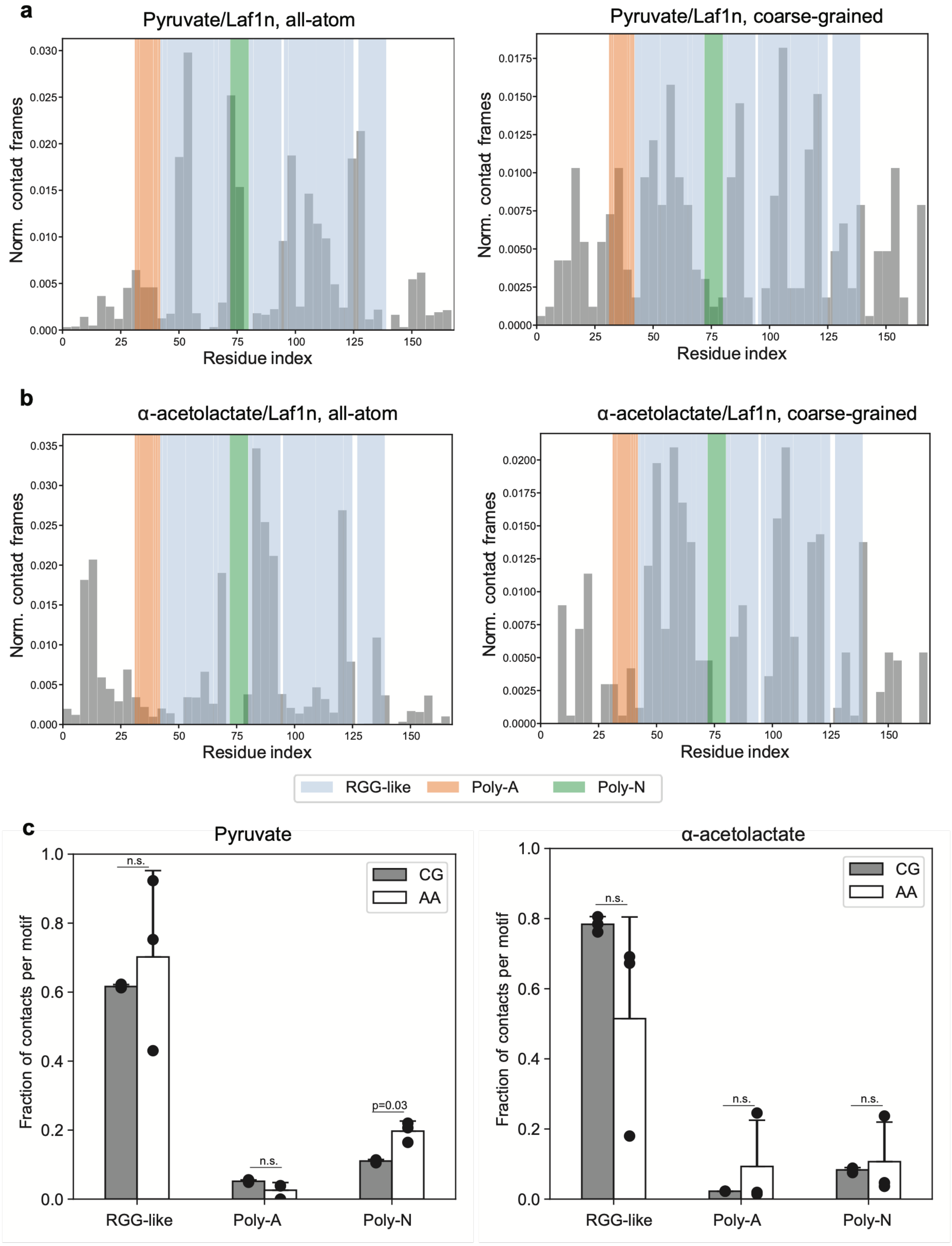


**Figure S9: Contacts between pyruvate and α-acetolactate fall primarily into identified motif regions.** In simulations of a molar excess of small molecule metabolite and Laf1n, distribution of the frequency in which a given protein residue is interacting with the small molecule is calculated and normalized such that the total area is equal to 1. For pyruvate in (a, left) all-atom and (a, right) coarse-grained simulations, representative spatial distributions show the majority of contacts occurring in RGG-like motifs. Similarly, for α-acetolactate, (b, left) all-atom and (b, right) coarse-grained simulations, again the majority of contacts occur in RGG-like motifs. The average fraction of contacts per motif region across three independently thermalized replicates is shown in (c). Statistical significance was calculated using a two-way ANOVA, where $p>0.05$ is denoted as not significant (n.s.).

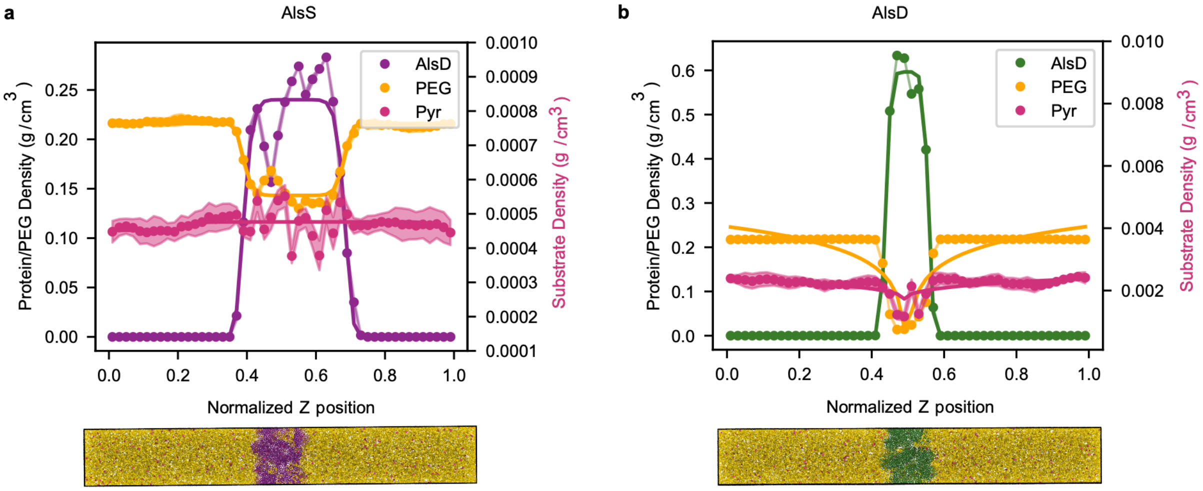


**Figure S10: Crowding-induced condensates do not preferentially partition pyruvate.** In residue-resolution molecular dynamics simulation with 20% v/v PEG and enzyme folded domains, a protein-rich phase and a PEG-rich phase was observed. Neither phase selectively partitioned pyruvate when composed of (a) AlsS or (b) AlsD.

### Kinetic model notes


Virginia Jiang


(Dated: July 2026)

#### SUPPLEMENTAL EQUATIONS FOR CLUSTER MODEL

##### A. Variables

This section is an extension of the continuum model developed by Castellana and colleagues for modeling small molecule metabolites within a system of radius $R_0$ that are generated or consumed by enzymes with a definable spatial distribution at steady state. Castellana et. al modeled 1) a linear cascade with nonenzymatic intermediate degradation and 2) a branchpoint at an intermediate. We model a branched pathway where the substrate $S_0$ is enzymatically converted to either an undesired intermediate $I_C$ and undesired product $P_C$ via enzymes $E_{C,1}$ and $E_{C,2}$, or a desired intermediate $I_B$ and desired product $P_B$ via enzymes $E_{B,1}$ and $E_{B,2}$. We assume enzymes are unsaturated and thus follow first-order rate kinetics. We sought to probe behavior when there is a locally elevated concentration of enzymes $E_{B,1}$ and $E_{B,2}$ colocalized with substrate $S_0$ and $I_B$, while competitor enzymes remain uniformly dilute. Variable enzyme concentration is described with the parameter $\nu$, which describes the ratio of the number density inside the cluster to the total number density for each enzyme $i$:

$$\nu_i = \frac{n_i^{\text{in}}}{n_i^{\text{total}}} \tag{1}$$

Variable substrate distribution that can be set through the partition coefficient $K_j$ for each small molecule $j$:

$$K_j = \frac{n_j^{\text{in}}}{n_j^{\text{out}}} \tag{2}$$

In a real system, there would likely exist multiple clusters, but here we assume the distance between clusters is much larger than $R_0$ in order to only consider the single-cluster case to impose a spherical symmetry.

We assume no azimuthal or colatitudinal variation in concentration. All equations therefore take the general form of the steady-state second order differential equation, where $D$ represents the diffusion constant and $\Phi_j$ represents the position-dependent concentration of molecule j in the system $(S, I_B, I_C)$ :

$$D\nabla^2\Phi - (C_{\text{prod}} - C_{\text{cons}})\Phi = \frac{d\Phi}{dt} = 0 \tag{3}$$

with solution:

$$\Phi(r) = \frac{C_{\text{prod}}r}{C_{\text{prod}} + C_{\text{cons}}} + C \sinh\left(\frac{r\sqrt{C_{prod} + C_{\text{cons}}}}{\sqrt{D}}\right) \tag{4}$$

where the rate of production $C_{\text{prod}}$ is given as:

$$C_{\text{prod}} = C_{\text{baseline}} + C_{\text{prod rxn}} \tag{5}$$

and the rate of consumption $C_{\text{cons}}$ follows

$$C_{\text{cons}} = C_{\text{baseline}} + C_{\text{cons rxn}} \tag{6}$$

We next set to define the position-dependent rates of metabolite production or consumption,

$$C_{\text{prod rxn, cons rxn}}^{\text{in,out}} = a_i^{\text{in,out}}\Phi_j^{\text{in,out}}(r) \tag{7}$$

We assume there is some basal rate of substrate generation defined by a constant coefficient $a_0$ in order to maintain steady state, such that the rate of baseline production outside is equal to $a_0S_0^{*,out}$ and inside is given by $a_0KS_0^{*,out}$. The baseline rate of production of intermediate $I_i$ in the dilute phase $a_0K_{I_i}I_i^{*,out}$; baseline production inside the dense phase is given by $a_0K_{I_i}I_i^{*,\text{in}}$.

Enzyme catalytic efficiencies $k = \frac{k_{\text{cat}}}{K_{\text{M}}}$ are setable for each enzyme. Rates of enzymatic activity for each enzyme $i$ for each j small molecule inside and out of the cluster are given by:

$$a_i^{\text{in, out}} = k_i * \Phi_j^{\text{in,out}}(r) \tag{8}$$

$C$ is some constant to be solved for with boundary conditions.

##### Boundary Conditions

For each small molecule j in the system $(S, I_B, I_c)$:

1. Continuity at condensate interface $(r = R_1)$

$$\Phi_j^{\text{out}}(r = R_1) = \Phi_j^{\text{in}}(r = R_1)$$

2. Flux continuity at condensate interface $(r = R_1)$

$$\left.\frac{d\Phi_j^{\text{in}}}{dr}\right|_{r=R_1} = \left.\frac{d\Phi_j^{\text{out}}}{dr}\right|_{r=R_1}$$

##### B. Model equations

For substrate: Inside

$$D\frac{d^2\Phi_S^{\text{in}}}{dr^2} - (a_0 K S_0^{*,out} + a_{B_1}^{\text{in}} + a_{C_1}^{\text{in}})\Phi_S^{\text{in}} + r a_0 K S_0^{*,in} = 0 \tag{9}$$

Outside

$$D\frac{d^2\Phi_S^{\text{out}}}{dr^2} - (a_0 S_0^{*,out} + a_{B_1}^{\text{out}} + a_{C_1}^{\text{out}})\Phi_S^{\text{out}} + r a_0 S_0^{*,out} = 0 \tag{10}$$

For intermediate B or C: Inside

$$D\frac{d^2\Phi_{I_{B,C}}^{\text{in}}}{dr^2} - (a_0 K_{I_{B,C}} I_{B,C0}^{*,out} + a_{B_1,C_1}^{\text{in}} \Phi_S^{\text{in}} + a_{B_2,C_2}^{\text{in}})\Phi_{I_{B,C}}^{\text{in}} + r(a_0 K_{I_{B,C}} I_{B,C0}^{*,out} + a_{B_1,C_1}^{\text{in}} \Phi_S^{\text{in}}) = 0 \tag{11}$$

Outside

$$D\frac{d^2\Phi_{I_{B,C}}^{\text{out}}}{dr^2} - (a_0 I_{B,C0}^{*,out} + a_{B_1,C_1}^{\text{out}} \Phi_S^{\text{out}} + a_{B_2,C_2}^{\text{out}})\Phi_{I_{B,C}}^{\text{out}} + r(a_0 K_{I_{B,C}} I_{B,C0}^{*,out} + a_{B_1,C_1}^{\text{out}} \Phi_S^{\text{out}}) = 0 \tag{12}$$

##### C. Observables

Performance is measured in terms of efficiency $\epsilon$, or the ratio of the rate of generation of product $P_{B,C}$ over the system volume to the total supply rate of substrate $S_0$. For $\epsilon_B$:

$$\epsilon_B = \frac{\oint_V a_B(r)\Phi_S(r)\,dV}{a_0 V S_0^{*,in}} \tag{13}$$

Selectivity $\chi$ is defined as the fraction of metabolic flux diverted to the product of interest $P_B$

$$\chi_B = \frac{\epsilon_B}{\epsilon_B + \epsilon_C} \tag{14}$$

98

### Supplementary Tables

**Supplementary Table 1**: Amino acid sequences used in this study.

| Name | Biological source | Size (#AA) | Sequence | Reference |
| --- | --- | --- | --- | --- |
| Laf1n (WT) | Amino acids 1-168 from N-terminus of ATP-dependent RNA helicase of the LAF-1 DEAD-box protein (*C. elegans)* | 168 | MESNQSNNGGSGNAALNRGG<br>RYVPPHLRGGDGGAAAAASA<br>GGDDRRGGAGGGGYRRGGG<br>NSGGGGGGGYDRGYNDNRD<br>DRDNRGGSGGYGRDRNYED<br>RGYNGGGGGGGNRGYNNNR<br>GGGGGGYNRQDRGDGGSSN<br>FSRGGYNNRDEGSDNRGSGR<br>SYNNDRRDNGGDG | [22,30] |
| AlsS | Acetolactate synthase from *B. subtilis* | 572 | LELTKATKEQKSLVKNRGAELV<br>VDCLVEQGVTHVFGIPGAKIDA<br>VFDALQDKGPEIIVARHEQNAA<br>FMAQAVGRLTGKPGVVLVTSG<br>PGASNLATGLLTANTEGDPVVA<br>LAGNVIRADRLKRTHQSLDNA<br>ALFQPITKYSVEVQDVKNIPEA<br>VTNAFRIASAGQAGAAFVSFP<br>QDVVNEVTNTKNVRAVAAPKL<br>GPAADDAISAAIAKIQTAKLPVV<br>LVGMKGGRPEAIKAVRKLLKKV<br>QLPFVETYQAAGTLSRDLEDQ<br>YFGRIGLFRNQPGDLLLEQAD<br>VVLTIGYDPIEYDPKFWNINGD<br>RTIIHLDEIIADIDHAYQPDLELIG<br>DIPSTINHIEHDAVKVEFAEREQ<br>KILSDLKQYMHEGEQVPADWK<br>SDRAHPLEIVKELRNAVDDHVT<br>VTCDIGSHAIWMSRYFRSYEP<br>LTLMISNGMQTLGVALPWAIGA<br>SLVKPGEKVVSVSGDGGFLFS<br>AMELETAVRLKAPIVHIVWNDS<br>TYDMVAFQQLKKYNRTSAVDF<br>GNIDIVKYAESFGATGLRVESP<br>DQLADVLRQGMNAEGPVIIDV<br>PVDYSDNINLASDKLPKEFGEL<br>MKTKAL | [39] |

| | | | | |
|---|---|---|---|---|
| AlsD | Acetolactate decarboxylase from *B. subtilis* | 256 | LEKRESNIQVLSRGQKDQPVS<br>QIYQVSTMTSLLDGVYDGDFE<br>LSEIPKYGDFGIGTFNKLDGELI<br>GFDGEFYRLRSDGTATPVQNG<br>DRSPFCSFTFFTPDMTHKIDAK<br>MTREDFEKEINSMLPSRNLFYA<br>IRIDGLFKKVQTRTVELQEKPY<br>VPMVEAVKTQPIFNFDNVRGTI<br>VGFLTPAYANGIAVSGYHLHFID<br>EGRNSGGHVFDYVLEDCTVTI<br>SQKMNMNLRLPNTADFFNANL<br>DNPDFAKDIETTEGSPE | [47] |

Supplementary Table 2: Plasmids used in this study

| Name | Description | Vector Type | Marker | Source |
|---|---|---|---|---|
| pKS901 | pET15b-T7-Amp-Hisx6-BsAlsS | pET15b | Amp | This Study |
| pKS902 | pET15b-T7-Amp-Hisx6-BsAlsD | pET15b | Amp | This Study |
| pKS903 | pET15b-T7-Amp-Hisx6-Laf1n(1-168) -BsAlsS | pET15b | Amp | This Study |
| pKS904 | pET15b-T7-Amp- Hisx6-Laf1n(1-168) -BsAlsD | pET15b | Amp | This Study |
| pVJ06 | pET15b-T7-Amp- Hisx6-Laf1n(1-168)-Laf1n(1-168) | pET15b | Amp | This Study |

74. pyblock: Reblocking analysis tools for correlated data.

75. Milo, R. & Phillips, R. *Cell Biology by the Numbers*. (Garland Science, Taylor & Francis Group, New York, NY, 2016).

76. García-Pérez, A. I. *et al.* Molecular Crowding and Viscosity as Determinants of Translational Diffusion of Metabolites in Subcellular Organelles. *Archives of Biochemistry and Biophysics* **362**, 329–338 (1999).
